# Natural selection and life history shape the evolution of the vertebrate mutation spectrum

**DOI:** 10.64898/2026.12.12.773582

**Authors:** Max Dippel, Kelley Harris

## Abstract

Germline mutation rates vary surprisingly little across vertebrates, but the mutation spectrum differs from species to species. Close relatives have more similar spectra than distant ones, suggesting that DNA damage and repair processes evolve over time, but the molecular and evolutionary causes of this divergence are largely unknown. Here, we use heterozygous sites in 529 vertebrate genomes to show that the mutation spectrum is shaped by both natural selection and life history. Because effective population size determines how effectively selection can overcome genetic drift, we measured how the spectrum covaries with genetic diversity. Across vertebrate orders, genomes with higher diversity contain proportionally more transitions, fewer C ↔A and C↔G transversions, and consistent shifts in mutational context dependence that are difficult to explain as consequences of GC-biased gene conversion or background selection. Most strikingly, each 10-fold increase in diversity is associated with a 2.5-fold reduction in the relative mutation rates of replication slippage hotspots. When selection is effective, mutation spectra appear to converge toward a shared optimum; when selection is weaker, spectra diverge and acquire features characteristic of defective repair. Generation time and other life-history traits do not explain this effect, but they leave signatures of their own, and larger-bodied species carry proportionately fewer mutations attributable to oxidative damage. Overall, these results suggest that the vertebrate germline mutation spectrum records life history as well as how effectively natural selection has honed DNA replication and repair.

## Introduction

The health of every species depends on faithful transmission of DNA from parents to offspring. Multiple conserved DNA repair and proofreading pathways work together to keep germline mutation rates low (Thomas A. Kunkel 2004). Within vertebrates, mutation rates are not only low but also strikingly uniform, spanning just a 10-fold range in mammals and a 40-fold range overall (Bergeron et al. 2023; M. Lynch et al. 2016). This uniformity is puzzling given the much larger diversity of life history strategies, developmental trajectories, and reproductive systems that affect the germ cells where heritable mutations arise (Manuel et al. 2026).

Several clues suggest that not every species maintains its low mutation rate in the same way. One such clue is the fact that species with the longest lifespans have the lowest mutation rates per year, both in their germ cells (Y. Wang and Obbard 2023; Zhu et al. 2025) and in some (but not all) somatic cells (Cagan et al. 2022; Milholland et al. 2017; Saeidi et al. 2026; Chin et al. 2022). This suggests that lower mutation rates have evolved independently in multiple lineages with long lifespans. Another clue is the variability of the mutation spectrum: a summary of the relative rates at which mutations occur in different genomic sequence contexts. Multiple studies have shown that the mutation spectrum exhibits strong phylogenetic signal, meaning that closely related species accumulate mutations in similar genomic contexts, while more distantly related species exhibit more divergent mutational biases (Harris and Pritchard 2017; Beichman et al. 2023; S. Lee et al. 2025; Pinhasi et al. 2026). These spectrum differences likely reflect differences in the relative intensities of endogenous mutational processes or in the efficacy of particular repair pathways (Harris and Pritchard 2017). In laboratory mice, for example, a spectrum difference between strains is caused by variation in the repair of oxidative DNA damage (Sasani et al. 2022). Species with similar overall mutation rates may therefore arrive at them through different balances of damage and repair.

In somatic tissues and cancers, mutation spectra can be used to identify the signatures of many mutagens and DNA repair defects (Alexandrov et al. 2020; Moore et al. 2021; Abascal et al. 2021). However, germline mutation spectra have proven more difficult to interpret within this framework. Some germline mutational signatures have been linked to housekeeping processes such as methylation, transcription, and DNA replication (Seplyarskiy et al. 2021; Ramos-Almodóvar et al. 2026), but most of the mutational signatures recently inferred from germline genomes have no known etiology (S. Lee et al. 2025; Pinhasi et al. 2026).

The phylogenetic structure of the normal germline mutation spectrum suggests that it has a substantial heritable component. However, only a few genetic variants that affect the germline mutation spectrum have been identified, and most are too rare to meaningfully contribute to mutation spectrum variation within or between species (Kaplanis et al. 2022; Sasani et al. 2022; Stendahl et al. 2023; Sherwood et al. 2023). These mutator alleles mostly occur in DNA repair genes and bias the mutation spectrum toward certain repair failure modes. Some increase cancer risk, but many are recessive and have no known heterozygous health or fitness effects (Kaplanis et al. 2022; Sherwood et al. 2023).

Population geneticists have long theorized that weakly deleterious mutator alleles should be more prevalent in species with stronger genetic drift and less efficient natural selection (M. Lynch 2010; Sung et al. 2012), but the relevance of this drift-barrier hypothesis to vertebrates has been questioned due to the correlation between the strength of genetic drift and generation time length (Bergeron et al. 2023; Y. Wang and Obbard 2023; Weinstein and Roy 2026).

Generation time changes can affect the mutation rate and spectrum by altering embryonic development, reproductive aging, and the relative proportion of mutations that occur during each life stage (Gao et al. 2016; Jónsson et al. 2017; Zhu et al. 2025). Since species with short generation times tend to have large effective population sizes (Chao and Carr 1993), life history provides a potential alternative explanation for many of the mutation rate differences that have been interpreted as the effects of nearly neutral mutator alleles.

Here, we show that species with large effective population sizes have recurrently evolved mutation spectrum features that distinguish them from species with smaller population sizes. This pattern is not driven by variation in life history or generation time, as body mass and generation time are associated with different mutation spectrum features than the ones associated with effective population size changes. The most distinctive feature of species with small effective population sizes is an increase in the rate of replication slippage errors, a hallmark of mismatch repair deficiency.

## Results

### Changes in genetic diversity are associated with predictable mutation spectrum shifts

To measure how vertebrate mutation spectra evolve, we used heterozygous sites from 529 genomes, most produced by the Vertebrate Genomes Project and its partner consortia (Lou et al. 2026; Rhie et al. 2021; Lewin et al. 2022; The Darwin Tree of Life Project Consortium 2022; Shaffer et al. 2022; Teeling et al. 2018; Mc Cartney et al. 2024; Feng et al. 2020; Parata, de Jong, et al. 2025; Parata, Anstiss, et al. 2025) (Table S1). Each genome is a diploid, haplotype-resolved assembly, so its heterozygous SNVs record mutations that arose in the recent ancestors of a single individual. We classified these SNVs by triplet context and rescaled these counts to human genome composition to control for differences in mutational opportunities. Because ancestral and derived alleles cannot be distinguished, we folded together mutation types that are related by a swap of the ancestral and derived alleles, leaving 52 triplet mutation channels rather than the standard 96 (Figure 1A; Methods). As heterozygosity decreases, sequencing errors make up an increasing proportion of SNV calls, so we excluded genomes with heterozygosity below θ = 4 × 10^−4^. We then resampled 223,220 SNVs at random from each species’ human-normalized spectrum, matching the genome with the fewest heterozygous sites, to ensure uniform measurement noise across species (Figure 1A).

**Figure 1:**
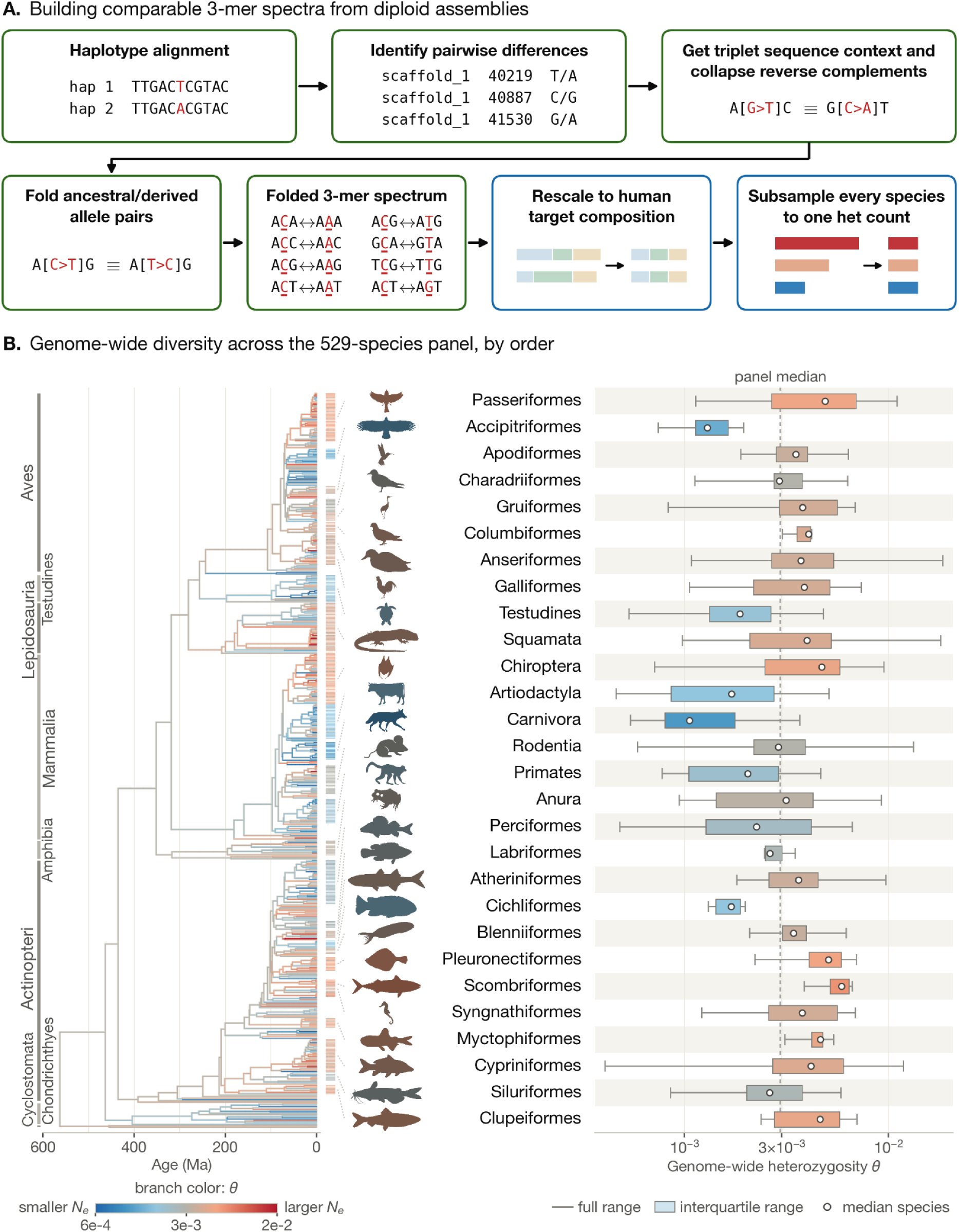
Measurement of mutation spectra from variation in genomes that traverse the range of vertebrate heterozygosities. **A.** Workflow for estimation of folded mutation spectra from heterozygous sites in diploid haplotype-resolved assemblies. **B.** Variation of heterozygosity across the phylogeny shows that high and low genetic diversity values are traversed by many diverse vertebrate orders.

Our goal was to measure the response of the mutation spectrum to the efficacy of natural selection, which depends on effective population size (*N _e_*). *N _e_* cannot be estimated from a single genome without a calibrated mutation rate, which is unknown for most of these species, so we used heterozygosity (θ = 4*N _e_*µ) as a rank-order proxy. Although θ scales with the mutation rate as well as with *N _e_*, per-generation mutation rates tend to be lower in large-*N_e_* species (M. Lynch 2010; Bergeron et al. 2023), meaning that mutation rate variation is unlikely to disrupt the rank order correlation between θ and *N _e_*. Across the panel, θ spans a 45.5-fold range (4.07 × 10^−4^ to 1.85 × 10^−2^). Most of this variation lies within taxonomic orders rather than between them: order membership explains 24% of the variance in log θ after adjusting for the number of orders (41% unadjusted), and the middle half of the range is spanned by 11 of the 14 orders with at least 10 species (Figure 1B). Substantial shifts in θ have therefore occurred many times, which lets us separate the response of the spectrum to θ from its phylogenetic history.

Consistent with previous work, we found that mutation spectrum differentiation is positively correlated with divergence time (Figure 2A, Mantel test on 139, 656 pairs *r* = 0. 61, *p* < 0. 001) (Mantel 1967; Beichman et al. 2023), implying that mutation spectra evolve over time. We hypothesized that mutation spectra should evolve more quickly in lineages with low *N _e_* due to weaker selection against mutators, and we confirmed that pairs of lineages with low θ have slightly higher divergence than those with high θ (Figure 2B). Species pairs with dissimilar θ also have more divergent mutation spectra than pairs with similar θ, particularly at low divergence times (Figure 2C). Both effects hold under independent contrasts: according to OLS on 528 contrasts with class fixed effects and order-clustered errors, the rate of mutation spectrum change falls with node θ (− 0. 37 ± 0. 07 per log_10_ θ, *p* = 1. 3 × 10^−6^) and rises with the θ difference between sister taxa (+ 0. 38 ± 0. 06, *p* = 9 × 10^−8^) (Felsenstein 1985; Garland et al. 1992). Faster divergence at low θ could reflect faster random drift of the spectrum, but drift alone predicts that a high-θ and a low-θ species should differ less than two low-θ species, and we see no such deficit. The spectrum therefore appears to respond directionally to Nₑ.

**Figure 2:**
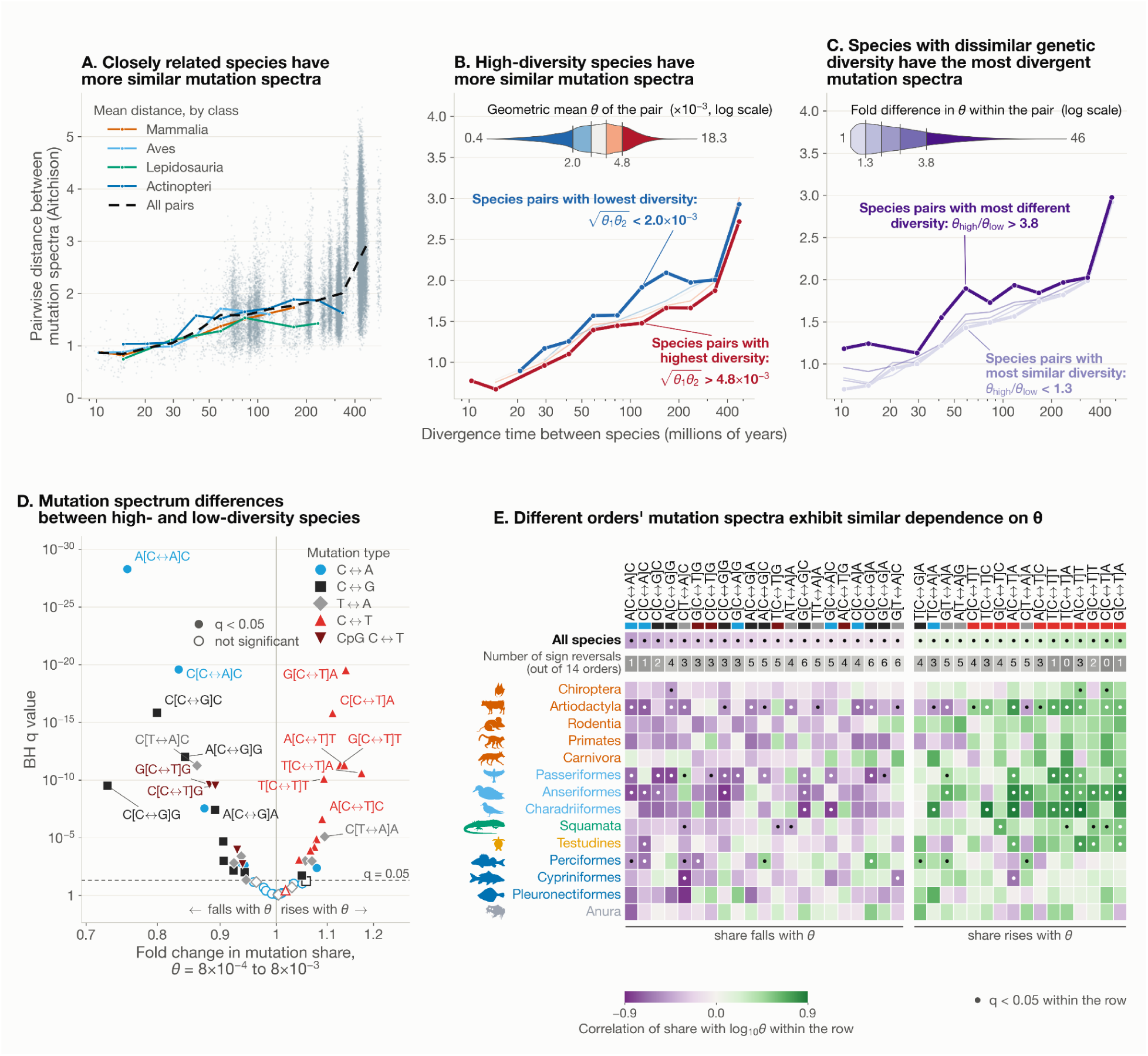
Mutation spectra vary as a function of phylogeny and effective population size. **A.** Pairwise distances between folded triplet mutation spectra (Aitchison distance, i.e. Euclidean distance after center-log-ratio transformation) increase with divergence time between species. Points are species pairs. Colored lines are binned means across pairs within the same vertebrate class and the dashed line is the binned mean over all pairs. **B.** Mean spectrum distances for pairs of species with similar heterozygosity (less than a twofold difference in θ). Species pairs are split into quintiles of the geometric mean 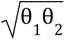. The lowest-diversity quintile (blue,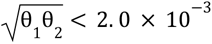) and highest (red, 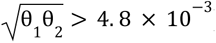) are drawn in bold, with the three intermediate quintiles faint. At a given divergence time, high-diversity pairs have more similar spectra than low-diversity pairs. Inset shows the distribution of geometric mean θ, colored by quintile. **C.** Mutation spectrum distances between all species pairs, split into quintiles of the fold θ difference between the two species. Pairs with the most dissimilar diversity (dark purple, max (θ)/ min (θ) > 3. 8) have more divergent spectra than pairs with similar diversity (palest line, max (θ)/ min (θ) < 1. 3), particularly at divergence times below about 150 million years. Inset shows the distribution of fold differences between heterozygosities, colored by quintile. **D.** Association of each folded triplet mutation class with heterozygosity (PGLS). The x-axis is the fold change in a class’s mutation fraction as θ rises from 8 × 10^−4^ to 8 × 10^−3^, and the y-axis is the Benjamini-Hochberg *q* value. Filled symbols are significant at *q* < 0. 05 (dashed line). Non-CpG transitions (red triangles) are more common in high-diversity species, whereas CpG transitions and several classes of transversions are more common in low-diversity species. All mutation fractions are rescaled to human genome composition. See Table S2 for detailed regression results. **E.** The same association estimated separately within each of the 14 orders represented by at least 10 species. Columns are the 37 mutation classes significant in **D**, ordered by *q* value from the most significant negative to the most significant positive. Color represents the PGLS correlation between a class’s share and log_10_ θ within that row; dots mark *q* < 0. 05. The second row counts the orders whose correlation has the opposite sign to the all-species correlation, regardless of significance. Order names are colored by class as in **A.**

To identify the mutation classes that respond predictably to changes in *N_e_*, we performed a phylogenetic generalized least squares (PGLS) regression against θ for the frequency of each of the 52 channels of the folded triplet mutation spectrum (Grafen 1989; Pagel 1999). 37 out of 52 channels showed significant associations with θ (Benjamini-Hochberg *q* < 0.05, Table S2) (Benjamini and Hochberg 1995) . The mutation types that are more frequent in low-diversity species are mostly C→A/T→G transversions and C→G transversions, but they also include the CpG transitions XCG↔XTG (Figure 2D). Conversely, all but five of the mutation types with positive diversity associations are non-CpG transitions. The T→A share falls only weakly with θ (slope − 0. 0036 ± 0. 0018, *p* = 0. 044). Most of these trends reproduce within individual orders containing 10 or more species (Figure 2E).

One process that could cause the mutation spectrum to respond to θ is GC-biased gene conversion (gBGC), which causes weak selection for G/C alleles in the context of heterozygous A/T:G/C SNVs (Galtier and Duret 2007; Galtier et al. 2018). gBGC is stronger in large populations and has a known spectral pattern, depleting C↔T and C↔A SNVs relative to C↔G and T↔A. The decline of C↔A with θ is consistent with this, but the rest of the θ response is not: heterozygosity is negatively associated with C↔G, not strongly associated with T↔A, and positively associated with C↔T. gBGC may contribute to the C↔A trend, but it cannot account for the overall pattern.

Another potential confounder is background selection. Purifying selection removes whole haplotypes linked to deleterious variants, which depletes genetic variation near conserved sites, a pattern that is strongest in species with high *N_e_* (Charlesworth et al. 1993; McVicker et al. 2009; Corbett-Detig et al. 2015). This has the potential to influence the mutation spectrum because conserved sites are distributed nonrandomly: in mammals and birds, protein-coding genes often occur in GC-rich regions (Bernardi et al. 1985), meaning that purifying selection could deplete mutations from GC-rich triplets and cause the mutation spectrum to depend on θ. However, bony fish have much less regional GC content variation than mammals, birds, and reptiles (Costantini et al. 2007) (Supplementary Figure 1A 2E), yet they have a similar mutation spectrum response to θ (Figure 2E). We performed GC-decile standardization on a subset of 34 genomes and found that this weakens the dependence of the mutation spectrum on θ by at most 10% (see Methods, Supplementary Figure 1B,C). We also used human genetic variation to characterize the mutation spectrum gradient that would result from tuning the depletion of variation from early-replicating genomic regions, which are also enriched for genes; we found that the effect was both too weak and moved the transition/transversion ratio in the wrong direction (Supplementary Figure 1D).

Another potential confounder is sequencing error, which is enriched for transversions compared to real variation, but implausibly high error rates would be required to explain why certain transitions increase in proportion by up to 17% over the course of a 10-fold increase in heterozygosity. Moreover, the contribution of sequencing error should decrease in proportion to θ, yet we see similar responses of the mutation spectrum to θ in the highest-diversity third of species and the lowest-diversity third of species (Supplementary Figure 2).

### The influence of life history on mutation spectrum evolution

Species with higher diversity tend to have “fast” life histories with earlier reproductive maturation and shorter generation times (Romiguier et al. 2014; Leffler et al. 2012). Since generation time and life history are well known to affect germline mutation rates and spectra (Kong et al. 2012; Gao et al. 2016; Thomas et al. 2018), we next tested whether the dependence of the mutation spectrum on θ might be a proxy for a life history effect. It is not: controlling the regression individually for female age at maturity, body mass, and longevity leaves the association between θ and the relative abundance of each mutation type essentially unchanged (Table S3).

We fit a joint model of the mutation spectrum as a function of θ and the age of female maturity, the closest generation time proxy in our data, and found that the age of maturity shifts 10 mutation classes, 5 of which are not significantly associated with θ. However, body mass variation has a stronger effect: in a joint model of the mutation spectrum as a function of θ and body mass, which shifts 35 mutation classes (*n* = 342 species with mass annotations, Figure 3A, Table S4). Adding maturity and longevity to the model shifts only one additional mutation class. Increased body mass is associated with increases in the fractions of C↔G and CpG↔ CpT, and with decreases in the fractions of C↔A and T↔A.

**Figure 3:**
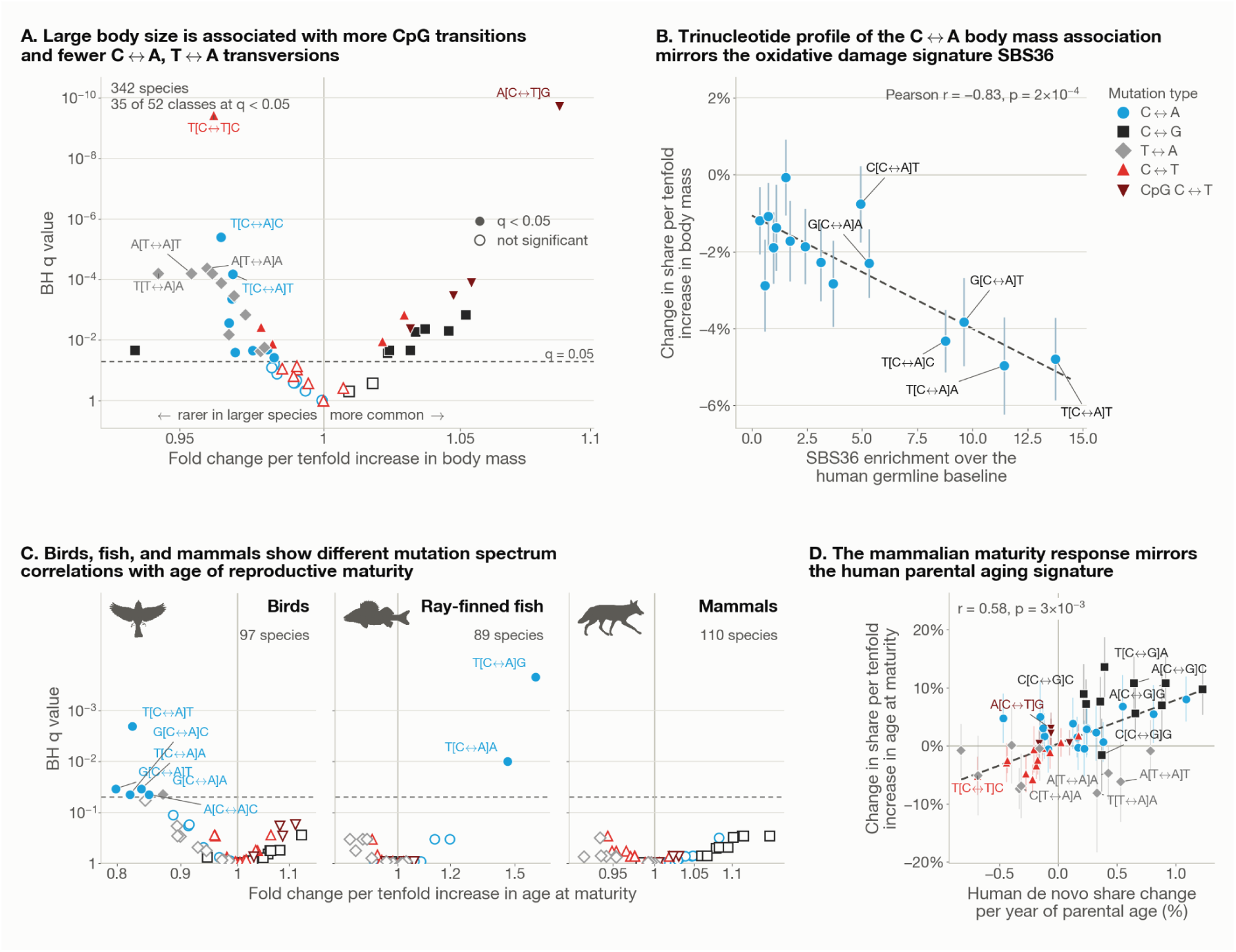
Dependence of the mutation spectrum on body mass and age of reproductive maturity. **A.** Association between body mass and the fraction of each folded triplet mutation class, controlled for heterozygosity (PGLS, 342 species with a measured adult mass). The x-axis is the fold change in a class’s fraction per tenfold increase in body mass; the y-axis is the Benjamini-Hochberg *q* value. Filled symbols are significant at *q* < 0. 05 (dashed line) and color and shape give the mutation type. Detailed regression results in Table S4. **B.** Effect of body mass on each of the 16 C↔A triplet classes (±SE, from the model in **A**) against that class’s enrichment in the oxidative damage signature SBS36 relative to the human germline spectrum. The classes most characteristic of SBS36 decline most steeply with body mass (Pearson *r* =− 0. 83, permutation *p* = 2 × 10^−4^). **C**. Association between female age at reproductive maturity and each mutation class within birds, ray-finned fish, and mammals, controlling for heterozygosity and body mass. Axes as in **A**. In birds, the maturity response resembles the body-mass response shown in **A**. Fish body masses were estimated from FishBase length-weight relationships (Rainer Froese and Pauly 2025). **D.** Change in the fraction of each mutation class per tenfold change in age of maturity (± SE, from **C**) plotted against the % change in the corresponding mutation class fraction per year of human parental age (phylogenetic simulation *r* = 0. 58, *p* = 0. 003). Human parental age effects are estimated from Icelandic trios (Halldorsson et al. 2019). *P* value from 20,000 simulations in which ages at maturity were randomized conditional on body mass and the phylogeny.

The response of C↔A mutations to body mass is well explained by the loadings of SBS36, the signature of oxidative DNA damage caused by MUTYH deficiency from the COSMIC mutational signature catalog (Figure 3B; Pearson ρ =− 0. 83, permutation p = 0.0002, Bejamini-Hochberg *q* = 0. 008 across 42 tests for similarity to C↔A-rich COSMIC signatures) (Alexandrov et al. 2020). None of the other 41 C↔A-rich COSMIC signatures match the signal at *q* ≤ 0. 01 (Table S5), though three others match at *q* ≤ 0. 05, including the oxidative damage signature SBS18. In contrast, neither SBS36 nor any other COSMIC signature predicts which C ↔A triplets change in abundance as a function of θ (*q* ≥ 0. 10 for all signatures). This suggests that smaller-bodied species accumulate a larger share of C↔A mutations from oxidative damage, through either more 8-oxoguanine lesions, less efficient repair, or fewer C↔A mutations from other sources. No COSMIC signature explained the body-mass effects on C→G mutations or non-CpG transitions after multiple-testing correction. Signature SBS41 correlates with the T↔A spectrum shift (*r* =− 0. 88, *q* = 0. 005), but its etiology is unknown. In 81 species with metabolic rate annotations in AnAge, metabolic rate did not explain additional variation of the body mass signature among species (*p* = 0. 92, see Methods).

To test whether these spectrum effects are consistent across vertebrates, we held out each vertebrate class in turn and estimated the effects of diversity and life history using the remaining species. We then tested whether these effects replicated in the held out class and estimated the strength of the signal relative to the effect size in the rest of the phylogeny (Methods; Table S6). The spectrum’s response to θ replicated within every class at 0.6 times to 1.2 times its phylogeny-wide effect (all *p* ≤ 0. 002, weakest in ray-finned fish and strongest in birds). The mass signal replicated within all four tetrapod classes at 0.5 to 1.9 times the phylogeny-wide effect (all *p* < 0. 001), though cetaceans do not match the global trend (Supplementary Figure 3) and fish show no detectable mass signal (0.54 times the phylogeny-wide effect, *p* = 0. 54). The body mass axis is also robust to including genomic GC content and CpG observed/expected as covariates (35 of 35 mass-associated classes remained significant, Methods).

Most species with age of maturity data (296 of 331) came from mammals (*n* = 110), birds (*n* = 97), and ray-finned fish (*n* = 89), so we tested for a maturity signal within each of these three classes. In birds and ray-finned fish, the mutation spectrum does respond to maturity after accounting for θ and body mass (phylogenetic simulation: mammals *p* = 0. 21, birds *p* = 0. 0016, fish *p* = 0. 015). The responses are largely distinct (Figure 3C, pairwise correlations -0.09 to 0.27): in birds, the maturity axis appears to explain additional variation along the body mass axis, while in fish, the effect is concentrated in just two mutation classes, TCA ↔ TAA and TCG ↔ TAG, whose frequencies rise 1.5-fold and 1.6-fold per 10-fold increase in age of maturity (*q* = 0. 010, *q* = 0. 0002). The closest COSMIC signatures are SBS52 and SBS48, both flagged as possible sequencing artifacts, and SBS91, a signature of unknown etiology previously seen in somatic tissues of a human POLE mutation carrier (Robinson et al. 2021). We cannot exclude the possibility that the signal is artifactual, but it survives multiple controls for assembly quality and persists in HiFi-only assemblies (Table S7).

While mammalian age of maturity does not significantly shift the triplet spectrum, it is associated with a nominally significant shift of the 5-channel mutation spectrum (phylogenetic simulation shift size 3.6x, *p* = 0. 042). More strikingly, its directional shift in triplet space tracks the dependence of human germline *de novo* mutation spectra on parental age (Figure 3D, *r* = 0. 61 across triplet mutation classes, phylogenetic simulation *p* = 0. 001), a well characterized signal (Jónsson et al. 2017) that has been used to infer historical human and Neanderthal generation times (Coll Macià et al. 2021; R. J. Wang et al. 2023). We found that the mammalian maturity signal also resembles the paternal age effect in dog *de novo* mutation data (Zhang et al. 2025) at the 5-channel level (*r* = 0. 99, 95% CI 0.65 to 1.00), providing additional evidence that the signature is a weak imprint of generation time variation across mammals (Supplementary Figure 4).

### Mutation rates of replication slippage hotspots are hypersensitive to genetic diversity

Triplet context does not capture all mutation spectrum variation among populations and species (Aikens et al. 2019; Beichman et al. 2023). Frequencies of some extended-context mutation types exhibit more variability among species than triplet mutation types do, including TTTAAAA→TTTTAAA, AAAATTT→AAATTTT, and CCCAAAA→CCCCAAA (Beichman et al. 2023). We noted that these mutation types are all examples of shifts between the boundaries of adjacent homopolymers, which are known to be hypermutable in mismatch-repair-deficient cells and model organisms (Meier et al. 2018; Lang et al. 2013; Zou et al. 2021; Rajaei et al. 2021; Lujan et al. 2025). Homopolymer boundary SNVs are thought to be the result of double slippage, where the primer and template DNA strands slip out of alignment during the replication of one repeat and back into alignment during replication of the second repeat, creating an insertion in one homopolymer and a deletion in the other (Figure 4A inset) (T. A. Kunkel and Soni 1988; Lang et al. 2013; Zou et al. 2021; Lujan et al. 2025). Although sequencing errors inflate many reports of hypermutability near repeats, sites adjacent to homopolymers appear to have genuinely elevated rates of substitutions that extend the homopolymer into neighboring sequence (McGinty and Sunyaev 2023).

**Figure 4:**
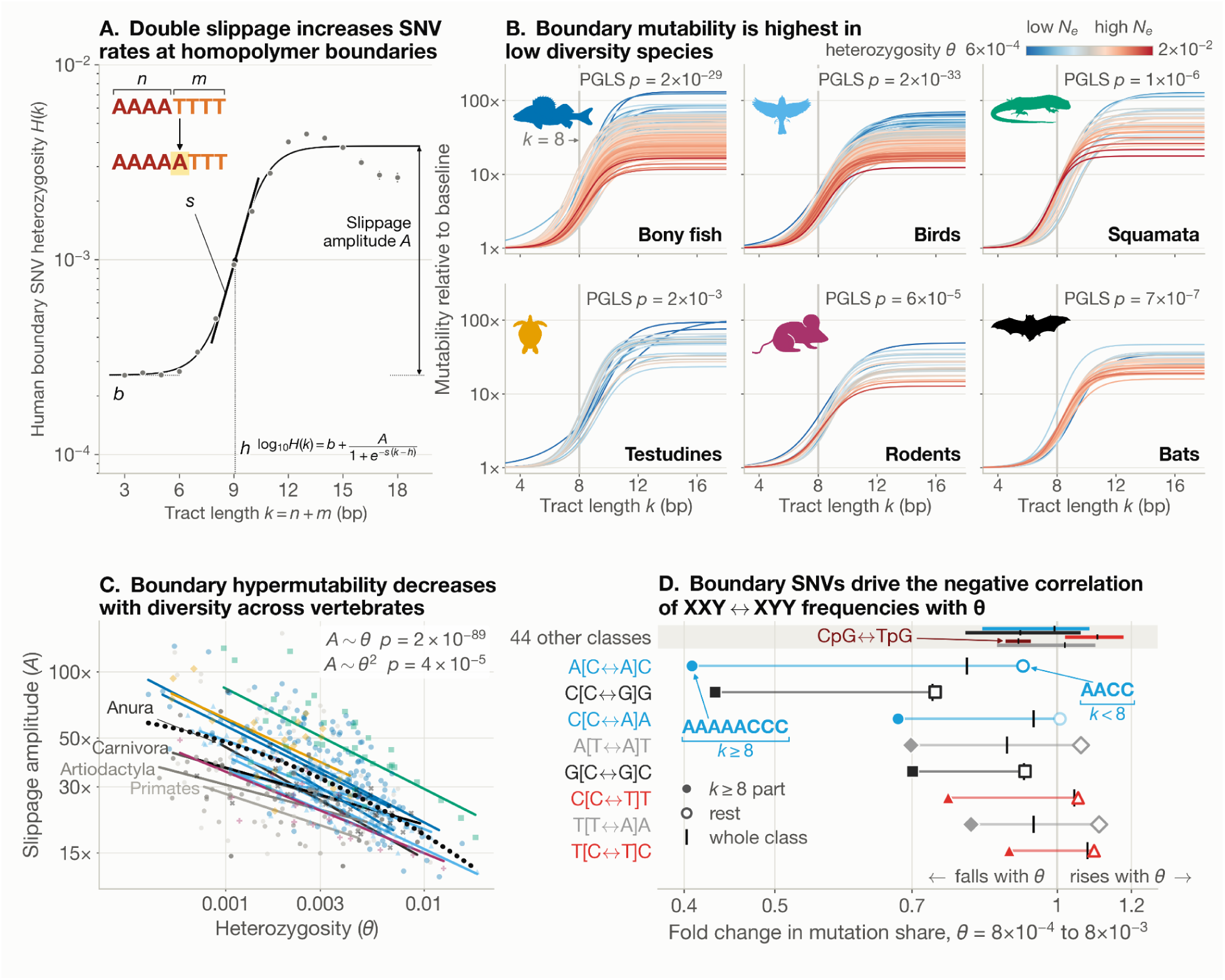
Slippage-related SNV hotspots at homopolymer boundaries appear to have higher mutation rates in species with lower diversity. **A.** Homopolymer run boundaries have elevated SNV frequencies due to slippage events that extend one run while contracting the other (pictured example: AAAATTTT → AAAAATTT). Overall heterozygosity of boundary SNVs in humans, *H*(*k*), is plotted here as a function of tract length *k* using the HPRC data (Liao et al. 2023). *H*(*k*) is flat at small *k*, rises steeply around *k* = 9, and plateaus about 15-fold above baseline around *k* = 13. The black curve is a logistic fit, log_10_*H*(*k*) = *b* + *A*/(1 + exp(− *s*(*k* − ℎ))), where *b* is the baseline log heterozygosity at short tracts, *h* is the midpoint of the increase, *s* is the steepness, and *A* is the slippage amplitude, the log_10_ fold increase from baseline to plateau. **B.** Logistic fits to homopolymer SNV frequency curves in vertebrate genomes organized by taxonomic order. The baseline *b* is subtracted from each curve to highlight variation in the slippage amplitude *A*. Curve colors denote heterozygosity, showing that low heterozygosity (blue) is associated with higher *A*. Vertical lines mark motif length *k* = 8, the threshold used to define long, slippage-prone motifs in panel **D**. See Table S9 for logistic curve slopes and sample sizes. **C.** Slippage amplitude *A* plotted versus θ across the whole vertebrate panel. Clade colors as in panel B, all other species in grey. The black dotted curve is the global PGLS regression fit with linear and quadratic terms in log_10_θ (*p* values shown for those two terms). See Supplementary Figure 9 for individual order regressions. **D.** Inferred fold change in mutation share as θ rises tenfold for the eight triplet classes of the form XXY↔ XYY, which are the classes that contain boundary SNVs. Each class is split into motifs of length *k* ≥ 8 (filled symbols) and the remainder (open symbols), with a black vertical line at the position of the whole class. Symbols are faded when correlation with θ is not significant (B.H. *q* ≥ 0. 05). The decline in frequency of XXY↔XYY classes with θ is almost entirely carried by SNVs at long motif boundaries (the *k* ≥ 8 part). The strip at the top shows the other 44 triplet mutation classes, grouped by 1-mer with CpG transitions separated from other transitions. Each line spans the range across triplet classes and a tick marks the median fold change. All spectra are rescaled to human trinucleotide composition.

We hypothesized that boundary SNV frequencies might vary with θ if selection sometimes fails to remove mutator alleles affecting mismatch repair. To develop a framework for testing this, we used variation from the Human Pangenome Reference Consortium (Liao et al. 2023) to investigate the reliability of boundary SNV calls and their dependence on the length of the underlying motif. We found that *X^n^ Y^m^X^n^*^+1^*Y ^m^*^−1^ mutation frequencies depend nonlinearly on the total motif length *n* + *m* = *k*: up to a motif length of ∼6 bp, the frequency stays low, close to that of the underlying triplet class *XYY* → *XXY*, then increases exponentially up to a motif length of ∼12 bp (Figure 4A). This length dependence is consistent with the previously proposed double slippage mechanism, as longer motifs experience more of the slippage events that can resolve as boundary SNVs. However, boundary SNV frequencies plateau at motif lengths greater than ∼12 bp, possibly because slippage events that occur very far from the boundary are unlikely to back-slip during replication of the downstream run. Although homopolymer sequencing can be error-prone even in long read genomes, human boundary SNVs have a similar site frequency spectrum to other human SNVs, suggesting they are dominated by true genetic variation rather than stuttering or other sequencing error (Supplementary Figure 5).

Dependence of boundary SNV rate on motif length is well captured by a logistic curve with parameters *b, h, s,* and *A* (Figure 4A). The background parameter *b* captures the baseline log_10_ frequency of *XYY* → *XXY* SNVs, while the amplitude *A* estimates the log-fold mutation rate difference between short motifs and long motifs. The parameters *h* and *s* describe the sigmoidal increase in mutation rate at intermediate motif lengths.

We fit a separate logistic curve to each species’ boundary SNV frequency distribution and found *A* to be strongly anticorrelated with θ (Figure 4B, Table S8). Slippage amplitude falls 2.5-fold for every tenfold increase in θ (PGLS slope − 0. 394 ± 0. 017 per log_10_ θ, *r* =− 0. 72, *p* = 1. 1 × 10^−85^ , *n* = 529 species). Boundaries between long homopolymers are hypermutable in every species, varying from about 15-fold above baseline to over 80-fold above baseline (2.5th and 97.5th percentiles). The curve parameters *h* and *s* also covary with θ, meaning that the higher amplitudes in species with lower diversity are achieved at slightly longer tract lengths (*h* falls 0. 52 ± 0. 03 bp per tenfold θ, *r* =− 0. 58, *p* = 4 × 10^−48^; *s* rises 0. 104 ± 0. 013 per bp, *r* = 0. 32, *p* = 3 × 10^−14^). Interestingly, the opposite is true of clades like squamates whose slippage amplitudes are high relative to θ: they have low *h* residuals and reach their high amplitudes earlier than expected for their θ (Supplementary Figure 6).

The negative correlation between boundary mutability and θ appears robust to a range of technical variables. The dependence of *A* on θ was unchanged with contig N50 and HiFi status as covariates (−0.40 in both models), and was similar in HiFi (−0.38, *n* = 320) and non-HiFi (−0.44, *n* = 209) assemblies. Contig N50 had a small effect of its own (−0.03 per tenfold N50, nominally significant at *p* = 0. 009), but the dependence becomes stronger when we exclude the lowest-diversity species (slope -0.45, *n* = 376). In order for sequencing errors at homopolymer boundaries to explain our results, about 90% of these calls in low diversity species (including humans) would need to be errors, which is not consistent with the normal appearance of their site frequency spectrum in the HPRC data. One force that could cause boundary SNV hotspots to appear proportionally colder in high diversity species is repeated mutation at the same sites, which occurs more often in highly heterozygous genomes, but it is too weak an effect to create the observed correlation given that no species is heterozygous at more than 9% of its long homopolymer boundaries.

To see how boundary SNVs fits into the broader dependence of the mutation spectrum on θ, we separated long homopolymer motifs (defined to have total length at least 8 bp, 3’ run at least 2 bp) from each of the eight compatible *XYY* ↔ *XXY* folded triplet mutation categories. We chose *k* = 8 as the length threshold because it is near the midpoint of the climb between the base mutation rate and the plateau (vertical lines in Figure 4B), meaning most motifs of at least 8 base pairs are hotspots whose mutation rate is determined by the balance between slippage and MMR. The long boundary SNV categories contain fewer mutations than the triplet categories, yet comprise 5 of the 9 strongest negative associations with heterozygosity (Figure 4D, Supplementary Figure 7) and drive much of the negative association of *XYY* ↔ *XXY* mutation frequencies with θ.

The decline of slippage amplitude with θ is nonlinear: it steepens as diversity increases (PGLS θ^2^ =− 0. 143 ± 0. 035, *p* = 4 × 10^−5^; Figure 4C). In the least diverse third of species, amplitude decreases about 2.1-fold per 10-fold increase in θ, while in the most diverse third of species, it decreases 3.7-fold (*p* = 4 × 10^−5^ for the difference). We found no comparable curvature in the response of the triplet spectrum to θ (p=0.25). Age at maturity and longevity do not significantly affect slippage once diversity is accounted for, but larger-bodied species have slightly lower amplitudes at a given θ (− 0. 0235 ± 0. 0074, *p* = 0. 0016, *n* = 342 species, Supplementary Figure 8). Overall, θ explains about half of the phylogenetically controlled variation in slippage amplitude, and body mass explains an additional 1.3%. We note that humans and other primates have low amplitude for their heterozygosity level, a pattern shared by several mammalian orders that is mostly unrelated to body mass (Figure 4C, Supplementary Figure 9).

### Somatic mutation spectra covary with germline spectra and identify determinants of homopolymer boundary mutability

It is possible that the mutation spectrum features associated with high θ are directly beneficial to fitness, but it is more likely that they are a side effect of selection for something else. The simplest explanation is that these features are caused by selection for a lower germline mutation rate. Another possibility, not exclusive of the first, is that selection acts to reduce mutation rates in cancer-prone somatic tissues and this perturbs the germline mutation spectrum due to shared proofreading and repair machinery. It is difficult to weigh the relative likelihoods of these possibilities, since little is known about whether somatic and germline mutation spectra covary between species.

To test for such covariation, we reanalyzed colon crypt SNVs from 15 mammalian species that were previously published by Cagan, et al (Cagan et al. 2022). Since 15 mammals provide too few independent contrasts to test how the mutation spectrum covaries with heterozygosity, we instead tested whether the compositional distances between species’ germline and somatic spectra were less than the distances between random pairs of germline and somatic spectra. For 8 species, we make a direct comparison to germline genomes of the same species. For the other 7 species, we paired the somatic spectrum with the germline spectrum of a related species (same genus to infra-order) for which a haplotype-resolved germline assembly was available (Table S10). We adjusted all mutation counts for triplet sequence context to eliminate germline/soma similarities caused by shared genome composition.

The somatic mutation spectra are built from many fewer SNVs than the germline spectra and should be interpreted with caution due to this sampling noise. Nevertheless, the colon spectra sit significantly closer to their matched germline spectra than to other species’ germline spectra (Figure 5A, permutation test p = 0.004). Somatic and germline mutagenesis therefore share species-specific features, presumably because they share proofreading and repair machinery. This suggests that selection acting on the mutation rate of any tissue might change the mutation spectra of other tissues.

**Figure 5:**
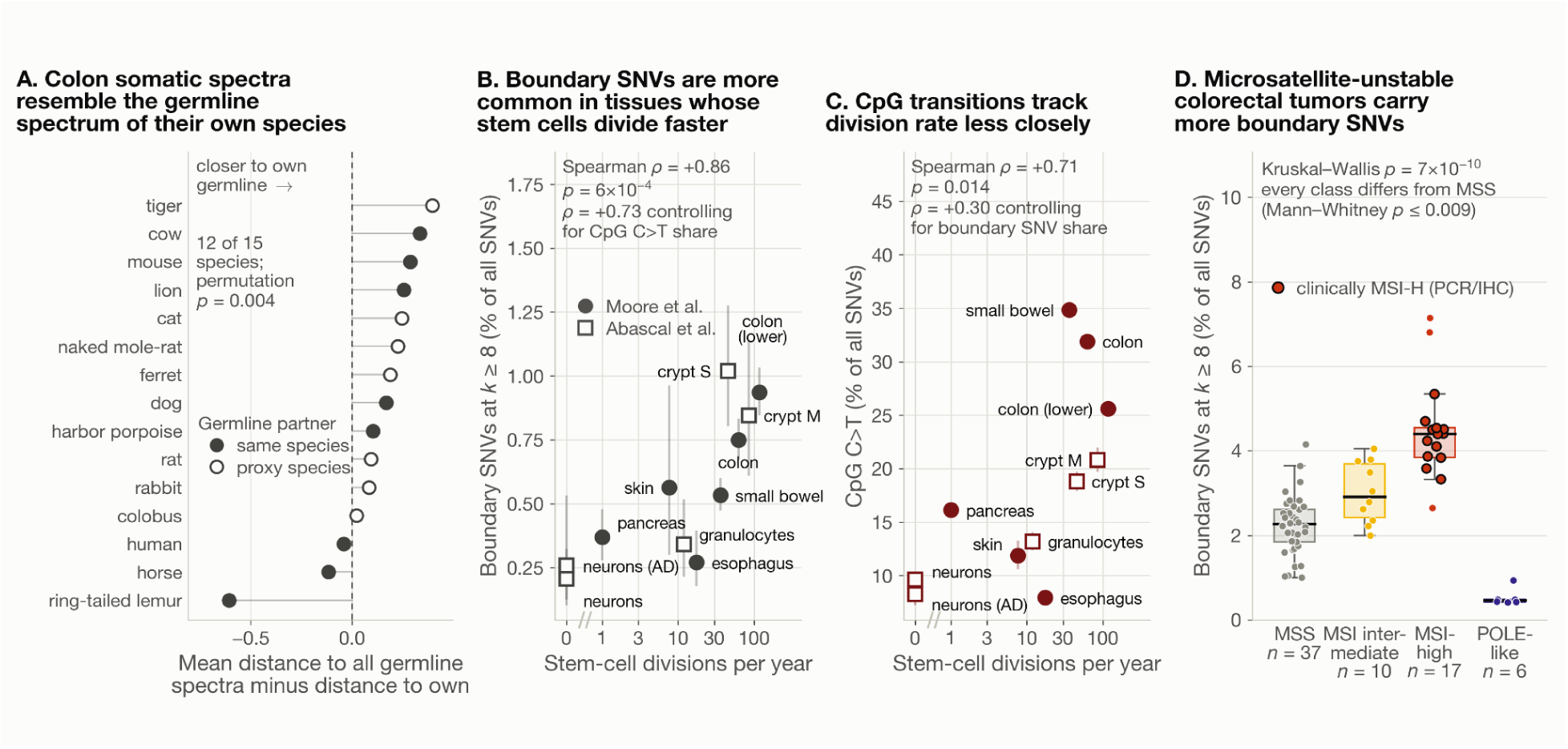
Somatic mutation spectra are influenced by shared germline architecture, rates of cell division per year, and microsatellite instability. **A.** For each of 15 mammals with colon crypt somatic mutation data (Cagan et al. 2022), the mean Aitchison distance from its colon spectrum to all 15 germline spectra minus the distance to its own germline partner. Germline partners are either the same species (filled circles) or the most closely related species in our panel (open circles, ranging from same genus to same infraorder) (Table S10). Positive values mean that the colon spectrum is closer to its partner than to the average germline. Twelve of 15 colon spectra are closer to their own partner than expected by chance (permutation *p* = 0. 004). Spectra are triplet-based, folded into 52 classes, and rescaled to human genome triplet composition. **B.** Fraction of all SNVs that are boundary SNVs at tract length *k* ≥ 8, plotted against stem cell divisions per year (Tomasetti and Vogelstein 2015) in 11 human tissue samples from Moore, et al. (circles) and Abascal, et al. (squares) (Moore et al. 2021; Abascal et al. 2021). The share of boundary SNVs rises with division rate (Spearman ρ = 0.86, p= 6 × 10^−4^; ρ = 0.73, p = 0.02 after controlling for the CpG→TpG share, a known mitotic clock (Alexandrov et al. 2015)). Bars are 95% binomial confidence intervals. Neurons, which do not divide, are drawn at zero left of the axis break. **C.** Compared to the proportion of SNVs that are boundary SNVs at motif length *k* ≥ 8, the proportion of SNVs that are CpG transitions is less strongly associated with cell division rate (ρ = 0. 71, *p* = 0. 014; ρ = 0. 30, *p* = 0. 4, after controlling for the boundary SNV share). **D.** Boundary SNVs (*k* ≥ 8) as a percentage of all SNVs in 70 colorectal tumors (Kim et al. 2026), grouped by repair class as inferred from each tumor’s indel-to-SNV ratio and mutation burden. An additional 28 tumors were excluded due to putative technical artifacts (see Methods). Tumors with intermediate or high microsatellite instability have higher boundary SNV fractions than microsatellite-stable tumors, and POLE-like hypermutated tumors have the lowest boundary SNV fractions (Kruskal-Wallis p = 7e-10, each class versus MSS, Mann-Whitney *p* ≤ 0. 009). Ringed points are tumors called MSI-high clinically by PCR or immunohistochemistry. The POLE-like share is low at least partly because polymerase errors create many non-slippage-related SNVs.

Theory predicts that selection against mutagenesis should be strongest in highly proliferative tissues, where mutations accumulate fastest and cancer risk is highest (Nunney 1999; Noble et al. 2015). We also know that inherited defects in mismatch repair, the main defense against replication slippage, cause cancer mainly in the epithelia of the colon and endometrium (H. T. Lynch and De La Chapelle 2003). We therefore hypothesized that the steep decline of boundary SNV rates with genetic diversity might reflect selection to protect proliferative somatic tissues, which in species with large *N_e_* would also lower germline slippage rates.

Our hypothesis implies that boundary SNVs should make up a larger share of somatic mutations in tissues with more stem cell divisions. To test this prediction, we compared boundary SNV rates among normal human tissues for which somatic mutation data has been published. We undertook this analysis using human somatic mutations that were previously identified in Nanoseq reads (Abascal et al. 2021) and microdissected clonal tissue patches (Moore et al. 2021). Since boundary SNVs occur at boundaries between repeats, they may be undercalled in short read data, but we still found that many of the somatic variants from these two datasets were boundary SNVs in motifs of 8 or more base pairs. The fraction of SNVs that are long motif boundary SNVs varied from 0.2% in neurons to 1% in some colon crypts, and this proportion correlated strongly with the rate of stem cell divisions per year (Figure 5B, Table S11, ρ = 0. 86, *p* = 0. 00063). This is at least as strong as the correlation of stem cell divisions per year with CpG transitions (Figure 5C, ρ = 0. 71, *p* = 0. 014), an established cell division clock (Alexandrov et al. 2015; Tomkova et al. 2024). Moreover, the boundary SNV clock survives correction for CpG transition rates (ρ = 0. 73, *p* = 0. 02), but the CpG transition clock does not survive a boundary SNV correction (ρ = 0. 30, *p* = 0. 04).

The second implication of our hypothesis is that boundary SNV frequencies should increase when MMR is impaired. This is consistent with the fact that previous descriptions of boundary SNVs mostly occurred in the context of MMR-deficient model systems (Meier et al. 2018; Lang et al. 2013; Zou et al. 2021; Lujan et al. 2025). To test whether boundary SNVs are enriched in human cells that have lost MMR *in vivo*, we classified colorectal tumors from a public dataset as microsatellite stable, unstable, or intermediate based on their indel-to-SNV ratios (see Methods) (Kim et al. 2026). We also classified a set with very high SNV burdens and low indel-to-SNV ratios as having POLE-like hypermutation (Supplementary Figure 10, Table S12, Methods) (Kim et al. 2026). Long motif boundary SNVs make up a median of 2.3% of SNVs in microsatellite-stable tumors, 2.9% in intermediate tumors, and 4.4% in microsatellite-unstable tumors, most of which were also called MSI-high clinically. In contrast, the long boundary SNV fraction was only 0.46% in POLE-like tumors, at least in part due to dilution of slippage-related mutations by proofreading errors. Together, these results show that boundary SNVs contribute to the mutation burden of highly replicative somatic tissues, and that their share of mutations rises when mismatch repair is lost.

## Discussion

A fundamental goal of evolutionary biology is distinguishing the effects of natural selection from random genetic drift. Here, we have shown that both forces play a role in mutation spectrum evolution. Certain mutation classes recurrently decrease in frequency when effective population size is high and increase when effective population size is low. This pattern is readily explained by the drift-barrier hypothesis: the idea that many mutations that raise the mutation rate drift neutrally in species with low genetic diversity but are readily removed by selection from the gene pools of species with high genetic diversity (Ohta 1973; M. Lynch 2010).

The drift-barrier hypothesis was originally proposed to explain the correlation between mutation rate and *N_e_* that exists among microorganisms (M. Lynch 2010; Sung et al. 2012). A similar correlation also exists within vertebrates, but it was not previously clear whether the cause was heritable variation in DNA repair efficacy or the negative correlation between *N_e_* and generation time (Bergeron et al. 2023; Weinstein and Roy 2026). Lengthening of the generation time can increase the mutation rate simply by leaving more time for germline aging, as is seen within human families (Kong et al. 2012). Our analysis shows that drift-barrier effects and life history effects are both relevant to the evolution of germline mutagenesis, as they cause distinct mutation spectrum perturbations. Two classical theories of somatic mutation rate evolution may be relevant as well. Martin and Palumbi posited that small-bodied animals have higher mutation rates per year due to higher oxidative damage rates caused by their higher metabolic rates (Martin and Palumbi 1993). This may contribute to the oxidative damage component of the body mass axis, though we found no evidence that metabolism drives this axis in a weakly powered test (only 81 species have AnAge metabolic rates). In addition, the negative correlation between mass and homopolymer slippage may reflect selection to control the somatic mutation load of highly replicative, cancer prone tissues in large-bodied species (Peto et al. 1975; Noble et al. 2015).

It is not clear why the mutation rates of long homopolymer boundaries are so sensitive to changes in *N_e_*. These sites make up less than 1% of the genome and only X% of the exome, so even large changes to their mutation rates are unlikely to have substantial fitness effects. We suspect that elevated boundary SNV rates are not directly deleterious, but are instead a symptom of mismatch repair deficiency that also creates additional mutations outside of homopolymer boundaries. MMR-deficient tumors accumulate excess mutations throughout the early-replicating portions of their genomes (Supek and Lehner 2015), which is where genes and other conserved regions are concentrated (Koren et al. 2014). This suggests that a modest attenuation of MMR due to nearly neutral mutator alleles could impose a substantial mutation load outside the boundary hotspots where MMR attenuation is most visible. However, MMR attenuation is unlikely to account for the mutation spectrum’s entire response to θ, as the θ response does not match the MMR signatures that appear in COSMIC.

We cannot use heterozygosity data to directly test whether low-diversity species have a shallower replication timing gradient than high-diversity species, since background selection is likely to disrupt any such pattern. We have shown that the findings of this paper are more robust to the effects of background selection as well as GC-biased gene conversion, but we do caution that the measured responses of the mutation spectrum to diversity and life history are likely distorted by these forces. In the future, de novo mutation measurements will be required to estimate these responses in an unbiased way, and to deduce the relative responses of complementary mutation types such as C→T and A→G. Somatic mutation measurements could potentially serve this purpose and also determine whether the most cancer-prone tissues show the largest spectral differences between species.

In order for MMR efficacy to wax and wane in response to changes in *N_e_*, mutations that alter MMR must occur relatively often and have relatively modest fitness effects. There is evidence supporting both of these claims in the context of tumors, microbial populations, and human genetic variation. 1 in 354 humans inherit Lynch syndrome variants that compromise MMR in the colorectal epithelium, leading to increased risk of microsatellite-unstable tumors (Park et al. 2025). Common inherited variants affecting MMR regulation also modify the somatic and germline expansion rates of long microsatellites including the repeats that cause Huntington’s disease and other neurodegenerative phenotypes (J.-M. Lee et al. 2025; Hujoel et al. 2026). Some of these human variants have risen to relatively high frequencies, meaning that they are not subject to strong purifying selection. Over millions of years of evolution, many similar variants could plausibly reach fixation, especially variants of small effect that arise in species with lower genetic diversity.Interestingly, humans and other primates have lower frequencies of slippage-related SNVs than other species with similarly low genetic diversity. Body mass explains little of this difference, and somatic mutation data from more species and tissues will likely be needed to identify its cause. Clade-specific departures like this one, together with the mutation spectrum’s broader dependence on diversity, suggest that modest constitutive differences in DNA repair arise and disappear often over the course of evolution, potentially modulating cancer risk, adaptability, and other complex traits that vary across the tree of life.

## Supporting information

Supplementary Figures 1 through 10

Tables S1 through S12

## Acknowledgements

We thank Phil Green, Annabel Beichman, and members of the Harris Lab for helpful discussions. We also thank Shannon Corrigan and the Ocean Genomes team for offering pre-publication access to seven genome assemblies. We acknowledge support from NIH Grant 2R35GM133428 to K.H.

## Data and code availability

All genome assemblies are public; accessions, BioProjects and submitting consortia for the 529 genomes are listed in Table S1. Assemblies were produced by the Vertebrate Genomes Project (Rhie et al. 2021), the Darwin Tree of Life Project (The Darwin Tree of Life Project Consortium 2022), the California Conservation Genomics Project (Shaffer et al. 2022), the Canadian BioGenome Project (“Canadian BioGenome Project,” n.d.), Bat1K (Teeling et al. 2018), the European Reference Genome Atlas (Mc Cartney et al. 2024), the Human Pangenome Reference Consortium (Liao et al. 2023) and individual laboratories, most under the Earth BioGenome Project (Lewin et al. 2018, 2022). Somatic data are from (Cagan et al. 2022; Moore et al. 2021; Abascal et al. 2021; Kim et al. 2026). Analysis code is available at https://github.com/harrispopgen/vertebrate-mutation-spectrum.

## AI Statement

We used Claude Code Fable 5.2, Opus 5.5, and Opus 5.0 for assistance with numerous tasks throughout this project, including the planning and execution of analyses, figure generation, literature review, data curation, and writing. The authors take full responsibility for the contents of the manuscript.

## Methods

### Mutation spectrum extraction

#### Genome processing and variant calling

We called SNVs from all haplotype-resolved long read genome assemblies using a pipeline developed by Lou, et al (Lou et al. 2026). Following their genome quality curation criteria and their parameter settings, we used minimap2/paftools to align the two haplotypes (hap1 and hap2) of each genome (Li 2018). We identified all single nucleotide differences between hap1 and hap2 as heterozygous SNVs.

#### Species panel and representative genomes

The analyzed panel contains 529 species: a subset of a panel where structural variation was studied by Lou, et al. (Lou et al. 2026). We excluded genomes whose heterozygosity was less than 4 × 10^−4^ to avoid interpreting mutation spectra that were too heavily contaminated by sequencing error. Some additional genomes analyzed by Lou, et al. were excluded due to data use restrictions or low accessibility for SNV calling. For each species with two or more genomes above our imposed minimum heterozygosity (33 species), we kept the one with the higher genome-wide θ. We assume that the higher-diversity genome is the better quality one because sequencing errors are more diluted and because failures of the haplotype-comparison pipeline tend to remove heterozygous sites rather than adding them (alternate sequence that failed to assemble, collapsed haplotypes, regions too divergent to align, and recent inbreeding).

#### Subsampling the same number of SNVs from each genome

Spectra estimated from more SNVs are less noisy, and SNV counts scale with θ as well as genome size. To remove these sources of variation in mutation spectrum measurement precision, we randomly sampled 223,220 SNVs from each genome, matching the smallest count in the panel (the stickleback *Spinachia spinachia*). This resampling was done by making a multivariate hypergeometric draw from the counts of SNVs across sequence context, making one random draw per genome with a fixed seed. Reference haplotype triplet counts were left unchanged. All mutation spectrum analyses use the subsampled counts unless stated otherwise.

#### Context annotation

Each SNV was annotated with its trinucleotide context using the reference haplotype. First, SNVs were classified into the 96 standard triplet channels by reverse-complementing triplet types that had a T or G on the reference haplotype at the SNV. For each genome we also counted the occurrences of each triplet on the reference haplotype and collapsed reverse complements of these triplet counts.

### Folding the triplet spectrum into 52 classes

Because the ancestral and derived alleles of the variants are not polarized, we cannot distinguish between the triplet classes X[Y→Z]W and X[Z →Y]W for any bases W, X, Y, Z. We therefore pooled these mirror channels together. Of the 96 channels, 88 form 44 mirror pairs and 8 are their own mirror (e.g. A[C→G]T), giving 52 unpolarized classes: 16 C↔T, 16 C↔A, 10 C↔G and 10 T↔A. We write them as, for example, A[C↔A]C. For figures, classes are grouped into five types: C→A/T→G, C→G, non-CpG C→T/T →C, CpG transitions and T→A.

#### Correcting for genome composition

To compare spectra between genomes with different sequence composition, we converted counts to rates per target within the callable portion of the paftools alignment and rescaled them to the composition of the human genome. Genomic composition of the callable regions was inferred by using the VCF to identify strings of SNVs that came from the same contig and counting motifs within the region of the contig spanned by the SNV string plus a margin on each end equal to half the distance between the edge SNV and the next-to-edge SNV. Each channel’s count was divided by its number of targets in the callable portion of the genome and multiplied by the count of the same triplet in the human genome; the rescaled counts were then pooled into the 52 classes and expressed as shares of the genome’s total.

### Calling long boundary SNVs

Eight of the 52 unpolarized triplet classes are SNVs of the form *XYY* ↔ *XXY*. These are the SNV types compatible with the double slippage mechanism that is thought to elevate mutation rates at the boundaries between homopolymers. For each of these SNVs, we identified the largest *n* and *m* for which the SNV lies at the boundary of the motif *X^n^ Y^m^* . For each pair of nucleotides X,Y and all *n*, *m* up to 20 bp, we counted the number of *XYY* ↔ *XXY* SNVs lying inside *X^n^Y^m^* motifs (counting longer repeat lengths as 20 bp repeats). We also counted the total number of *X^n^ Y^m^* motifs in the accessible portion of the reference genome, not counting motifs that lie inside a larger motif from the same family. We normalized the extended spectrum of boundary SNVs using these fine-scale denominators. Because long tracts are much rarer in some genomes than in humans, this split needs the composition correction at the level of each (*n, m*) cell rather than each triplet. Each (*n,m*) count cell’s rate was multiplied by the number of the same cell in a human genome from the HPRC panel (sample SAMN17861653), itself rescaled per triplet to hg38. Cells were corrected as polarization mirror pairs, (*n, m*) with (*m* − 1, *n* + 1), because the two cells of a pair are indistinguishable in unpolarized data; the pair’s rate is (O₁ + O₂)/(T₁ + T₂). Pairs with fewer than 1,000 targets in a genome were pooled within their class and a tract-length bin (*k* = 3–7, 8–11, 12–15, 16–19, ≥ 20). Non-boundary channels keep the triplet-level correction. For some analyses, the extended spectrum was summarized by grouping together all *X^n^Y ^m^* boundary SNVs regardless of bases X and Y if their total length *k* = *n* + *m* was the same; for these analyses, we added mutation classes together after performing fine-scale context normalization. Similarly when we calculated the total fraction of SNVs within each boundary class that occurred at long motifs (*k* ≥ 8, *m* ≥ 2), we counted long tract SNVs after performing fine-scale context normalization.

#### Site Frequency Spectra (Supplementary Figure 5)

Errors from misassembly or misalignment are typically private to one haplotype and produce an excess of singletons. In contrast, a class that mutates recurrently becomes depleted of singletons due to infinite sites model violations. Alleles at every *X^n^Y ^m^* boundary of GRCh38 were read directly from the HPRC Minigraph-Cactus alignment without a variant caller: a substitution is a haplotype carrying the extending base at the first position of the receding run, and a 1 bp length change is a haplotype whose receding run is one base shorter or longer than the reference’s. Boundary classes were binned by their own heterozygosity, and the folded spectrum (88 haplotypes) and singleton proportion were computed per bin and compared with the genome-wide SNV spectrum folded the same way. Folding caps the derived frequency at half the sample, so it understates singleton depletion.

### Phylogeny estimation and phylogenetic regression

#### Provenance of the phylogeny

The phylogeny used in this paper was extracted from the Open Tree of Life synthetic tree (synthesis opentree16.1, taxonomy OTT 3.7draft3; (Hinchliff et al. 2015)) through its API. Species names were matched with exact TNRS matching. Thirteen names that failed to match, or matched a genus rather than a species, were resolved manually: 8 synonyms, 4 recent splits placed at the position of the species they were split from, and one genus-only identification (*Dibamus sp.*, placed as *D. smithi*). Tips were matched to the induced subtree by OTT identifier rather than by label. The pruned tree is fully bifurcating. Branch lengths were assigned using TimeTree 5 (see Divergence times). Phylogenetic covariances are computed as shared root-to-ancestor path lengths.

#### Phylogenetic least squares regression

For each folded mutation spectrum class and each species, we calculated the proportion of the species’ SNVs that fall into this class after normalization to human sequence contexts. We then regressed this humanized proportion against log₁₀ θ by generalized least squares with Pagel’s λ (Grafen 1989; Pagel 1999), estimated by maximum likelihood on [0, 1] for each regression separately. We report the slope, its standard error, and a two-sided *t*-test with *n* − 2 degrees of freedom. To put fits with different sample sizes on a common scale, the heatmaps show the correlation implied by the fit, 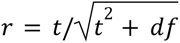. *P* values were corrected with the Benjamini–Hochberg procedure within each set of tests that share a sample: over the 52 classes for each row of the 52-class analyses, and over the 60 parts for each row of the k ≥ 8-split analysis (Benjamini and Hochberg 1995). For Fig. 2D, fold changes are the ratio of the fitted shares at θ = 8×10⁻³ and 8×10⁻⁴, computed from each class’s own GLS intercept and slope.

### Comparison of θ dependence within and between taxonomic orders

We repeated every regression within each order represented by at least 10 species (14 orders), pruning the covariance matrix to the order’s species and re-estimating λ. A two-sided binomial sign test asks whether the per-order slopes of a class share a sign more often than expected by chance.

Pagel’s λ for log₁₀ θ itself, estimated the same way with an intercept-only model, is 0.75. Among the 28 orders with at least five species, order membership explains 29.2% of the variance in log₁₀ θ.

### Pairwise mutation spectrum distances and independent contrasts

#### Mutation spectrum distances

To calculate pairwise distances between mutation spectra for Fig. 2A–C, we used the 52-class triplet spectrum. Per-channel mutation counts and triplet denominators were rescaled to human reference composition. The normalized fraction of each mutation type was calculated and centered-log-ratio (CLR) transformed (Aitchison 1982).

Triplets with fewer than 1% of the genome’s median target count were excluded, and genomes with an empty channel were dropped rather than given a pseudocount. To equalize precision, every species was subsampled to a common total of 223,220 SNVs (redrawn if a channel came out empty). The distance between two species is the Euclidean distance between their CLR vectors (Aitchison distance).

#### Divergence times

The panel contains 139,656 pairs of species. For each pair, we calculated their divergence time based on phylogeny node ages from TimeTree5 (Kumar et al. 2022). For each bifurcating node of the Open Tree topology, we sampled up to three pairs of panel species whose most recent common ancestor on our tree is that node, with one species from each daughter clade. We mapped each species to its NCBI taxon identifier and queried TimeTree’s pairwise endpoint for the precomputed median divergence time, using the median over pairs as the node’s age.

For 146 out of 528 nodes that were not dated by TimeTree or had an age older than the age of an ancestor, nodes were left undated rather than forced, processing nodes from root to tips so that the deeper estimate is kept. We then used BLADJ (Webb et al. 2008) to evenly space each of the undated nodes between their nearest dated ancestor and nearest dated descendant, adjusting these ages as necessary to ensure that each node is older than all of its descendants. Pairs spanning the same node disagreed by more than 10% at only 14 nodes.

Divergence times were then organized into 12 log-spaced bins from 8.7 to 563 Myr; the 140 pairs younger than 8.7 Myr were excluded, and bins with fewer than 25 pairs are not shown. In Fig. 2B we used only pairs with similar diversity, the half of all pairs with the smallest |Δlog₁₀ θ| (|Δlog₁₀ θ| ≤ 0.30), and split them into quintiles of the pair’s mean log₁₀ θ. In Fig. 2C we split all pairs into quintiles of |Δlog₁₀ θ| (edges 0.11, 0.24, 0.38 and 0.58; maximum 1.66). Quintile edges were set once on the whole pair distribution. The correlation between spectrum distance and divergence time was tested with a Mantel test (999 permutations of species labels; Pearson r = 0.61, p < 0.001) (Mantel 1967).

#### Independent contrasts

To formally test whether mutation spectra evolve faster at lower diversity, we computed Felsenstein’s phylogenetically independent contrasts at every bifurcating internal node of the dated tree (Felsenstein 1985; Garland et al. 1992). At each node, the contrast between its two daughters is 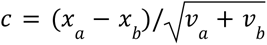, where *x* is the 52-dimensional CLR spectrum and *v* the branch length extended by the daughter’s reconstruction variance. Ancestral spectra and log₁₀ θ were reconstructed with the same weights, 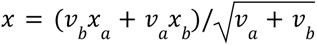 The local rate of spectrum evolution is |c|², from which we subtracted the expected contribution of counting noise. We regressed log₁₀ |c|² on the node’s reconstructed log₁₀ θ, on the difference in log₁₀ θ between its two daughters (|Δθ|), and on log_10_(*v_a_* + *v_b_*) to absorb any remaining dependence of rate on branch length (Garland et al. 1992). Fits are ordinary least squares with fixed effects for vertebrate class and standard errors clustered by order. Across 528 contrasts, the rate falls with node diversity (−0.37 ± 0.07 per log₁₀ θ, *p* = 1. 3 × 10^−6^) and rises with the diversity difference between sister lineages (+0.38 ± 0.06, *p* = 9 × 10^−8^). Both terms keep their sign at cherries only (162 contrasts; node θ p = 0.048, |Δθ| p = 0.012), at deeper nodes only (386; p = 0.005 and 0.0015) and with order fixed effects added (548; p = 0.008 and 0.001); the node-θ term is still significant at cherries once order fixed effects are added (*p* = 0. 028).

#### Simulation of the effect of linked selection on the mutation spectrum (Supplementary Figure 1)

Across a representative subset of 34 vertebrate genomes, SNVs and targets were counted in 100 kb windows. We regressed the log ratio of diversity in the GC-richest fifth of windows to the diversity in the GC-poorest fifth of windows against θ. To ask whether this gradient could produce the dependence of the mutation spectrum on θ, each genome’s spectrum was recomputed with diversity equalized across deciles of window GC content, and projected onto the panel-wide θ loadings; the same genomes enter raw and standardized, so the change in slope is a paired comparison, with an interval from bootstrapping genomes. The GC-context axis (mean centered log ratio of classes with two G/C flanks minus those with two A/T flanks, within C↔A, C↔G and C↔T) was treated the same way. All slopes are computed by PGLS. Standardizing removes all GC-correlated diversity whatever its cause, so it bounds the contribution of linked selection from above. Separately, we simulated the spectrum shift expected if larger populations only lose diversity from early-replicating DNA: human spectra for the late, middle and early replicating thirds of the genome were mixed in proportion to their diversity, and the early third’s weight was reduced per tenfold θ by the observed GC gradient (the middle third by half as much). q values for the simulated shifts come from a block bootstrap over 50 kb bins.

### Homopolymer boundary SNVs

#### Calculating the length dependence of boundary SNV frequencies in human data (Fig. 4A)

We used SNVs from the HPRC v1.1 Minigraph–Cactus GRCh38 VCF (Liao et al. 2023), keeping biallelic and split multiallelic single-base substitutions and counting each distinct variant once. Homopolymer boundaries (*X^n^Y^m^*, m ≥ 2) were enumerated on hg38 with arms capped at 20 bp; boundaries with k < 5 were sampled 1 in 50 and weighted accordingly. We masked extensions that would create a CpG and the *X^n^YX^p^* gap-fill configuration, since both of these configurations introduce an extra source of hypermutability.

Let *B _n_*_,*m*_ be the set of sites in the genome that are boundaries between a homopolymer of length *n* and a homopolymer of length *m* with at least 40 called haplotypes, and let *b* be any site in this set. We computed the probability that two random haplotypes *i,j* differ at *b*, *H _i_*_,*j*_ (*b*), and summed *H _i_*_,*j*_ (*b*) over all boundaries within *B _n_*_,*m*_ . The boundary heterozygosity at tract length *k* is then

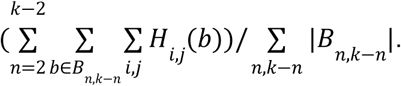

#### Logistic model

We modeled the log₁₀ rate as a logistic function of tract length:

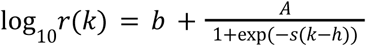

where b is the baseline rate at short tracts, A the log₁₀-fold rise from baseline to plateau (the amplitude), h the midpoint and s the steepness. The model was fitted by Poisson maximum likelihood to the summed counts with log(boundaries) as an offset, over k = 3–18, pooling all 12 boundary types and using only k bins with at least 500 boundaries (Nelder–Mead from multiple starts). Uncertainty comes from 200 bootstrap replicates resampling (type, n, m) cells. For the human panel b = −3.59 ± 0.06, A = 1.18 ± 0.10 (a 15-fold rise), h = 9.07 ± 0.14 and s = 1.11 ± 0.25. Points beyond k = 18 (to k = 30, from the uncapped table) are shown for reference but were not fitted.

### Per-species fits (**Fig. 4B, C**)

For every genome we fitted the same logistic model to boundary-SNV extension counts and boundary targets, k = 3–18, all 12 boundary types pooled, bins with at least 500 targets, requiring at least 8 bins. Bounds were A > 0, s > 0 and 3 ≤ h ≤ 22. We drew 200 bootstrap replicates over cells. Fig. 4B plots each species’ curve minus its own baseline, *A*/(1 + exp(− *s*(*k* − ℎ))), for six clades.

#### Amplitude versus diversity

We regressed A on log₁₀ θ across the 529 species by PGLS, with Pagel’s lambda estimated by maximum likelihood on the TimeTree-dated tree, and repeated the fit within each clade in Figure 4B. A falls by 0.39 ± 0.02 per log₁₀ θ (p = 1 × 10^−85^), and h falls too (−0.52 ± 0.03, p = 4 × 10^−48^). Technical covariates did not change the estimated slopes.

With log₁₀ contig N50 and HiFi status as covariates it is still −0.40. Contig N50 itself has a small effect (−0.03 per log₁₀ N50, p = 0.009), while HiFi status has none (p = 0.7). Subsets gave similar slopes: −0.38 for HiFi assemblies only (n = 320), −0.44 for non-HiFi only (n = 209) and −0.45 for the 376 species with short-boundary heterozygosity ≥ 4×10⁻⁴.

Because A is a ratio of two rates within one genome, overall call sensitivity and the per-generation mutation rate cancel. A uniform per-site error rate compresses A and so biases the slope toward zero. Subtracting an error floor of 10–50% of the lowest baseline rate steepens it to −0.41 to −0.50. Correcting H for recurrent mutation (infinite-alleles or two-allele) gives −0.38 and −0.37. We calculated amplitudes using human-normalized mutation counts, but obtained similar results using unnormalized counts (humanized and raw *A* correlate at *r*=0.89 across genomes).

#### Robustness of slippage amplitudes to assembly contiguity

In genome assemblies with more fragmented alternate haplotypes (alternate contig N50 below 500 kb), there is increased potential for our pipeline to undercall variation in repetitive contexts such as homopolymer boundaries. We therefore repeated the headline fits excluding genomes with alternate contig N50 below 500 kb or 300 kb, and separately with log₁₀ alternate N50 as a covariate. The fits were the 52-class θ PGLS, mass given θ, the SBS36 correlation and the A–θ slope. Alternate N50 is uncorrelated with θ (Spearman -0.08).

#### Definition of long vs short homopolymer motifs

In the analysis of the 60-dimensional extended mutation spectrum (Supplementary Figure 7), a motif with a boundary SNV is considered “long” if k = n + m ≥ 8 with m ≥ 2 (the extending run may be a single base). We chose k = 8 because it lies near the midpoint h of the human and per-species curves, so most boundaries at or above it are in the slippage-dominated regime. Fits, λ and BH correction are as in the 52-class analysis, with BH over 60 parts per row and one genome per species. For the rank-change arrows in Supplementary Figure 7, we re-pooled each split class (long plus remainder) in the same cell-corrected table and refitted it, so that the arrows show the effect of the split alone.

### Curvature of the response of boundary SNV frequencies to θ

We fitted a PGLS model explaining slippage amplitude as a quadratic function of diversity: A ∼ θ + θ², with θ centered, and compared slopes among thirds in a joint model with third-specific intercepts and slopes (Figure 4C). We also refitted the triplet spectrum response to θ within the same θ terciles to measure its robustness to the sequencing errors that are more prevalent at lower θ (Supplementary Figure 2).

### Covariation of the slippage curve parameters with heterozygosity (Supplementary Figure 6)

For each genome, the slippage curve was fit as a logistic function of tract length *k*:

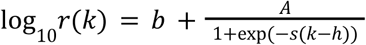

on the human-standardized, subsampled spectra described above, and each parameter was summarized by its bootstrap estimate. Species with more than one genome were represented by the median of their genomes’ estimates. We tested whether steepness *s* and midpoint *h* depend on heterozygosity by phylogenetic generalized least squares (PGLS), regressing each parameter on log₁₀ θ across the 529 panel species under a Brownian covariance matrix computed from the TimeTree phylogeny. For each fit we report the slope with its standard error, the two-sided *p* value from the *t* statistic, and the partial correlation ρ = 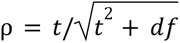. A quadratic term in log₁₀ θ was added to the midpoint model because it significantly improved the fit − 0. 20 ± 0. 07, *p* = 0. 003. The fitted lines in panels Supplementary Figure 6A,B are the PGLS fits shifted vertically to pass through the mean of the plotted species, because the PGLS intercept estimates the value at the root of the tree and not the average of living species. To ask whether amplitude and midpoint are related beyond their shared dependence on θ, we fit *h* on log₁₀ θ, its square and *A* by PGLS and report the coefficient of *A* (Supplementary Figure 6C). For display, each species is plotted at its amplitude residual from a quadratic PGLS fit of A on log₁₀ θ and its midpoint residual from the line in Supplementary Figure 6B; amplitude residuals are shown as fold differences because *A* is on a log₁₀ scale. Within-order relationships (Supplementary Figure 6D) were estimated by fitting *h* on log₁₀ θ by PGLS separately within each of the 14 orders shown in Supplementary Figure 9, using the corresponding submatrix of the phylogenetic covariance, and each order’s p value tests its own slope against zero. To extend the comparison from the midpoint to the plateau, we computed for each species the tract length at which its fitted curve reaches 90% of its amplitude, ℎ + ln(9)/*s*, and analyzed it with the same two models (log₁₀ θ alone; log₁₀ θ, its square and *A*).

### Life history

We compiled life history traits from AnAge (Tacutu et al. 2018; Bird et al. 2020; Soria et al. 2021), the Amniote Life History Database (Myhrvold et al. 2015), ReptTraits (Oskyrko et al. 2024), and FishBase (Rainer Froese and Pauly 2025) (version 04/2025, accessed through the rfishbase parquet mirror). For each trait, sources were queried in that order of priority and the first non-missing value was used, without averaging across databases.

Species names were matched directly or through curated synonym tables. All traits were log-10 transformed:

| **Trait** | **Sources, in order of priority** | **Notes** | **Species** |
|---|---|---|---|
| Adult body mass (g) | AnAge; Amniote | Measured adult mass; includes 43 fishes | 342 |
| Adult body mass of fishes, estimated (g) | FishBase | Predicted from maximum length with FishBase length–weight parameters. Kept as a separate variable and used only where stated | 185 |
| Female age at maturity (d) | AnAge; Amniote; FishBase | FishBase: median over female and unsexed records of age at first maturity, or of the mean of the reported minimum ages where that is missing | 331 |
| Maximum longevity (y) | AnAge; Amniote; FishBase; ReptTraits; COMBINE; AmphiBIO; (Kolora et al. 2021) | Species-level records only. Where the panel name is absent from a source, a synonym or the species from which a recent split was described was used (11 species); values from other congeners were not used | 338 |
| Annual fecundity (offspring per year) | AnAge; Amniote | Litter or clutch size multiplied by litters or clutches per year; tetrapods only | 251 |
| Generation length, mammals (d) | COMBINE | Reported values only; imputed values were excluded because they are partly modeled from body mass | 88 |
| Generation length, birds (d) | Bird et al. 2020, Table S1 | Computed as F + S/(1 − S) from age at first breeding F and adult survival S, where both are reported | 69 |
| Basal metabolic rate (W) | AnAge | Used with the body mass of the animals measured | 81 |

For fish species without available data on adult body mass, body mass was estimated from FishBase length/weight relationships (R. Froese et al. 2014) as *a*(0. 62 *L_max_* , *TL*)^*b*^. The factor 0.62 is the FishBase-wide median ratio of common length to maximum length. These FishBase estimates were bias-corrected by +0.08 log₁₀ g against the 56 fish with AnAge weights (not restricted to our panel, median absolute error 0.25 log₁₀ g).

### Spectrum response to life history

#### Per-class models

The response, tree and λ fitting are those of the 52-class θ regressions: the class’s humanized share, the TimeTree phylogeny, and Pagel’s λ by maximum likelihood for each model. For each trait *T*, restricted to the species that have *T*, we fitted three models per class: y ∼ θ, y ∼ θ + *T* and y ∼ *T*. *P* values were Benjamini–Hochberg corrected over the 52 classes within each trait and term. For each trait we report how many classes remain significant for θ, the correlation across classes of the θ slopes with and without *T*, and the median ratio of controlled to uncontrolled slopes among classes significant in the reference fit. The body-mass analyses (Fig. 3A) use the *T* coefficient of y ∼ θ + log₁₀ mass on all 342 species with adult mass. A class’s relative effect is that coefficient divided by the class’s mean share, i.e. d log share per log₁₀ *g*.

#### Joint model and variance shares

On the 223 species with adult mass, female maturity and longevity, class shares were z-scored. For each class, λ was fitted once in the full model (θ + all three traits), and every nested model for that class was refitted under the same covariance so that explained sums of squares are on one scale. The traits’ joint contribution is SS(θ) − SS(θ + traits), compared with the variance θ explains on its own and summed over the 52 classes.

Mass alone recovers 62% of the variance the three traits explain jointly. We also used PGLS to measure the response of slippage amplitude *A* to θ, θ^2^, adult body mass, age of maturity, and maximum longevity.

#### The dominant trait axis

We transformed all 52 mutation class shares by the inverse Cholesky factor of a single phylogenetic covariance matrix (Pagel’s λ fixed at the median of the per-class estimates), which makes the residuals independent across species. Before performing this decomposition, we removed the effect of log_10 theta by regression. The fitted life-history component was then decomposed by singular value decomposition (a rank-1 reduced-rank regression). The resulting trait score correlates with mass at r = 0.90.

#### Generation length and metabolic rate

Mammals with reported generation length and birds with generation length computed from Bird et al. (2020) were fitted as z-scored share ∼ θ + mass + generation length, with λ fixed per class from the full model as above. We report variance explained by each trait beyond θ and beyond the other, and a one-degree-of-freedom test. That test uses a composite score: each species’ standardized shares projected on the mass-given-θ t-vector fitted on species outside the test set. For metabolism, residual log₁₀ BMR from a PGLS allometry on measured mass (with a separate intercept per class) was added to composite ∼ θ + log₁₀ mass.

#### Cross-validation of the mutation spectrum responses to life history

Each vertebrate class, and each order with at least 10 species, was held out in turn. The effect of the tested trait (heterozygosity, body mass, or maturity) on every mutation class was estimated from the remaining species and collapsed to one axis, weighting each class by its *t* statistic divided by the standard deviation of its share. Held-out species were scored by projecting their spectra onto this axis, and the score was regressed on the trait within the held-out group by PGLS with the same covariates. The reported ratio is the within-group slope divided by the slope expected if the effect were identical inside the group, after removing estimation noise from the axis; 1 is full replication and 0 none. Groups were combined by DerSimonian–Laird random-effects meta-analysis (DerSimonian and Laird 1986).

### Robustness of the body-mass axis

#### Within orders

Genome architecture, especially isochore structure, differs sharply between clades, so a between-clade effect could pass for a mass effect. We tested whether the mass axis survives within orders in three ways:

● adding order fixed effects to y ∼ θ + mass for each class, so that mass is estimated from within-order variation only;
● for each order with at least 8 species and a log₁₀ mass SD of at least 0.3, correlating its 52 within-order mass slopes with the slopes fitted on all other orders (leave-one-order-out);
● projecting each species’ standardized shares on the leave-one-order-out mass t-vector, fitting this composite score ∼ θ + mass within each order, and combining orders by inverse-variance meta-analysis (all orders, then mammals, birds and reptiles separately).

### Genome composition

Let *N_C_* be the number of C’s in the callable genome, equivalent to the number of C-centered triplets. Let *N_CG_* be the number of CpG motifs. Let *L* be the total length of the genome. Genomic GC content is then *N_C_* /*L* and observed/expected CpG content is 2*LN _CG_*/*N^2^_C_*. Both GC content and CpG observed/expected were added as covariates to y ∼ θ + mass for each class. Regional GC content (the SD of GC in 100 kb and 1 Mb windows) and CpG-island share came from a streamed scan of the subset of assemblies it covered, with the base model refitted on that same subset.

### Characterization of the age of maturity axes

#### Test for a single shared life history axis versus separate mass and maturity axes

To test whether maturity carries signal beyond its correlation with body mass and phylogeny, we simulated maturity from its own phylogenetic regression on mass (same tree, same λ, same residual variance), refitted the joint model for each simulated trait, and compared the squared length of the observed vector of relative coefficients with its simulated distribution. Correlations between maturity vectors and other signatures use the same simulated traits for their *p* values.

If mass and maturity act through a single index, the 52 maturity coefficients are proportional to the 52 mass coefficients. We measured the loss of fit from imposing this proportionality, minimized over the mixing angle between the two traits, and obtained its null distribution from a parametric bootstrap that preserves the covariance of residuals among classes.

#### Spectrum shifts with parental age in humans and dogs (Figure 3D, Supplementary Figure 4)

Using de novo mutations from Icelandic trios (Halldorsson et al. 2019) and from dog pedigrees (Zhang et al. 2025), we fitted a linear probability model for each mutation class *c*, P(mutation is class c) ∼ father’s age + mother’s age, with ages centered. The effect is the summed coefficient (or the father’s alone, where stated) divided by the class’s share, giving the fractional change in share per year of parental age; intervals are from resampling trios. These per-class effects were correlated with the per-class maturity coefficients of the joint model, with *p* values from the phylogenetic simulation above. We used summed parental age for humans and paternal age for dogs because the human and dog trio datasets have different age structures. In humans, maternal and paternal age are highly correlated, so separating the effects requires using the phased subset of DNMs, which widens the confidence intervals. In dogs, maternal and paternal age are almost uncorrelated so estimating them separately is straightforward.

#### Assembly-quality controls for the fish maturity signal

The fish maturity signal is concentrated in the classes TCG↔TAG and TCA↔TAA, which are associated with some sequencing-artifact signatures. To investigate the possibility that this axis is artifactual, we recomputed the maturity effect on these mutation classes with a number of assembly quality variables as covariates, including primary and alternate contig N50, the ratio of haplotype assembly spans, and HiFi status. We also measured these effects separately in HiFi and non-HiFi assemblies, within fish orders, and leaving out each order in turn.

### Mutational signature comparisons

#### Devising a common scale to compare mutational signature loadings to the body mass axis

Suppose the relative germline exposure to mutational signature *s* decreases with body mass. For each mutation class *c*, let *s_c_* be the share of class *c* in signature *s*, and let *b_c_* be the relative proportion of class *c* in some baseline mutation spectrum. In this setup, a small increase in body mass removes a small amount *E* of signature *s* from the baseline spectrum *b*. This changes the log share of class *c* by − *E*(*s _c_*/*b_c_* − 1). As signature *s* is subtracted from the baseline, the proportion of each mutation type *c* should then change at a rate proportional to *s _c_*/*b_c_* . Empirically, the PGLS mass coefficient of mutation type *c* is what describes how quickly the fraction of this mutation type responds to a small change in body mass. Therefore, if signature *s* explains the movement of the mutation spectrum in response to mass, we expect variation in the PGLS coefficients across mutation types *c* to be correlated with variation across *c* in *s _c_*/*b_c_* . This is the correlation pictured in Figure 3B, restricting the test to C↔A mutations and comparing the body mass PGLS coefficients to the loadings of SBS36.

Both PGLS coefficients and mutational signature loadings are expressed in the framework of hg38 triplet composition, so target abundance cancels. COSMIC’s 96 channels were folded into the 52 unpolarized classes with the same function used for the species spectra.

#### SBS36 test

Over the 16 C↔A classes we computed the Pearson correlation of x (SBS36) with y (the empirical shifts associated with body mass), with a two-sided *p* from 20,000 permutations of *y*, and drew a line by weighted least squares with weights 1/SE².

#### Mutational signature screens

Within each mutation type (C→A, C→G, T→A, C→T), every COSMIC v3.4 signature with at least 15% of its mass in that type was tested the same way. Signatures COSMIC flags as possible sequencing artifacts were excluded. A permutation-based *p*-value was calculated for each candidate signature, and *p* values were BH-corrected across candidates.

#### Somatic mutation analyses

##### Mammalian colon crypts

We used the per-crypt SNV calls of Cagan et al. (Cagan et al. 2022). To annotate them with sequence context, we used the same reference genome that Cagan, et al. used for variant calling. Identical calls within a species were collapsed, and we required at least 95% agreement between the reported reference allele and the reference sequence. Giraffe was excluded because its call coordinates could not be matched to its reference, leaving 15 species (571 to 55,365 SNVs per species; about 265,534 in total). Each somatic spectrum was paired with a germline spectrum from our panel: the same species for 8 species (human, lion, dog, ring-tailed lemur, horse, harbor porpoise, cow and mouse), and otherwise the closest available relative (tiger with jaguar, cat with puma, rat with the African grass rat, ferret with the American mink, colobus with the green monkey, rabbit with the mountain hare, and naked mole-rat with the North American porcupine). Mouse and cow were not represented in our panel by a suitable genome, so we generated their germline spectra separately with the same alignment and variant-calling settings. For cow, we compared the two haplotype assemblies of a single Bos taurus individual (GCA_977927265.1 and GCA_977927225.1) (Hettasch et al. 2026). Because inbred laboratory mice carry almost no heterozygosity, the mouse germline spectrum was instead built from single-nucleotide differences between the assemblies of two inbred strains, C57BL/6NJ (GCA_029237415.1, used as the reference) and DBA/2J (GCA_029234015.1) (Ferraj et al. 2023).

Somatic and germline spectra were built identically: per-triplet rates with a pseudocount of 0.5 over the triplet counts of each species’ own reference genome, rescaled to hg38 triplet composition, folded into the 52 classes and CLR transformed. For normalization, we computed each genome’s triplet composition within the positive masks annotated as callable by Cagan, et al. For each soma we computed its Aitchison distance to all 15 germline spectra and summarized the match as the mean of those 15 distances minus the distance to its own partner. We tested whether somatic spectra are closer to their own partners than expected by permuting partner labels among the 15 somata (20,000 permutations), using the mean own-partner distance as the statistic.

### Human tissues and stem-cell divisions

We used the somatic SNVs of Moore et al. (laser-capture microdissection with low-input whole-genome sequencing; colon, lower colon, small bowel, esophagus, skin and pancreas) and Abascal et al. (duplex NanoSeq; colonic crypts sequenced singly and in groups, granulocytes, and neurons from controls and from Alzheimer’s disease donors), pooling donors within each tissue (Moore et al. 2021; Abascal et al. 2021).

Estimates of stem cell divisions per year were obtained from the literature (Tomasetti and Vogelstein 2015), and neurons were assigned a stem cell division rate of zero. Tissues without an estimate of stem-cell divisions per year were omitted. For each tissue, we computed the share of SNVs that are long boundary SNVs (extensions at k ≥ 8, m ≥ 2, in all six junction types, with arms capped at 20 bp), using the same boundary annotation as for the germline, and the share that are CpG C→T transitions. Associations are Spearman correlations across the 11 tissues. Partial Spearman correlations control each clock for the other. Error bars are exact (Clopper–Pearson) 95% binomial intervals on the shares.

#### Colorectal tumors

We used whole-genome somatic variant calls for 99 colorectal tumors from a Korean cohort ((Kim et al. 2026); EVA ERP183697), of which 98 downloaded intact. We classified these tumors by microsatellite instability status using two quantities: the ratio of indels to SNVs, and SNV burden per Mb (SNVs over a 3,000 Mb genome). Tumors with a ratio of at least 1.0 were classed MSI-high, and those with a ratio from 0.4 up to 1.0 MSI-intermediate.

Below a ratio of 0.4, tumors with at least 100 SNVs per Mb were classed POLE-like (all had ratios below 0.05), and those with 10–100 SNVs per Mb formed the excluded uniform-burden group. The rest were classed MSS. Using this procedure, we classified 37 tumors as microsatellite stable (MSS), 10 as MSI-intermediate, 17 as MSI-high, and 6 as POLE-like (Supplementary Figure 10). A fifth group of 28 tumors with uniform burdens of 29–49 SNVs per Mb and k ≥ 8 shares of 1.09 ± 0.09%, 25 of them clinically MSS, looked technical rather than biological and was excluded, leaving 70. Clinical MSI status from PCR or immunohistochemistry is shown for reference. The long boundary SNV share was computed as above on hg38, over all SNVs. Classes were compared with a Kruskal–Wallis test and with two-sided Mann–Whitney tests against MSS.

