## Supplementary Figures 1 through 10 for "Natural selection and life history shape the evolution of the vertebrate mutation spectrum"

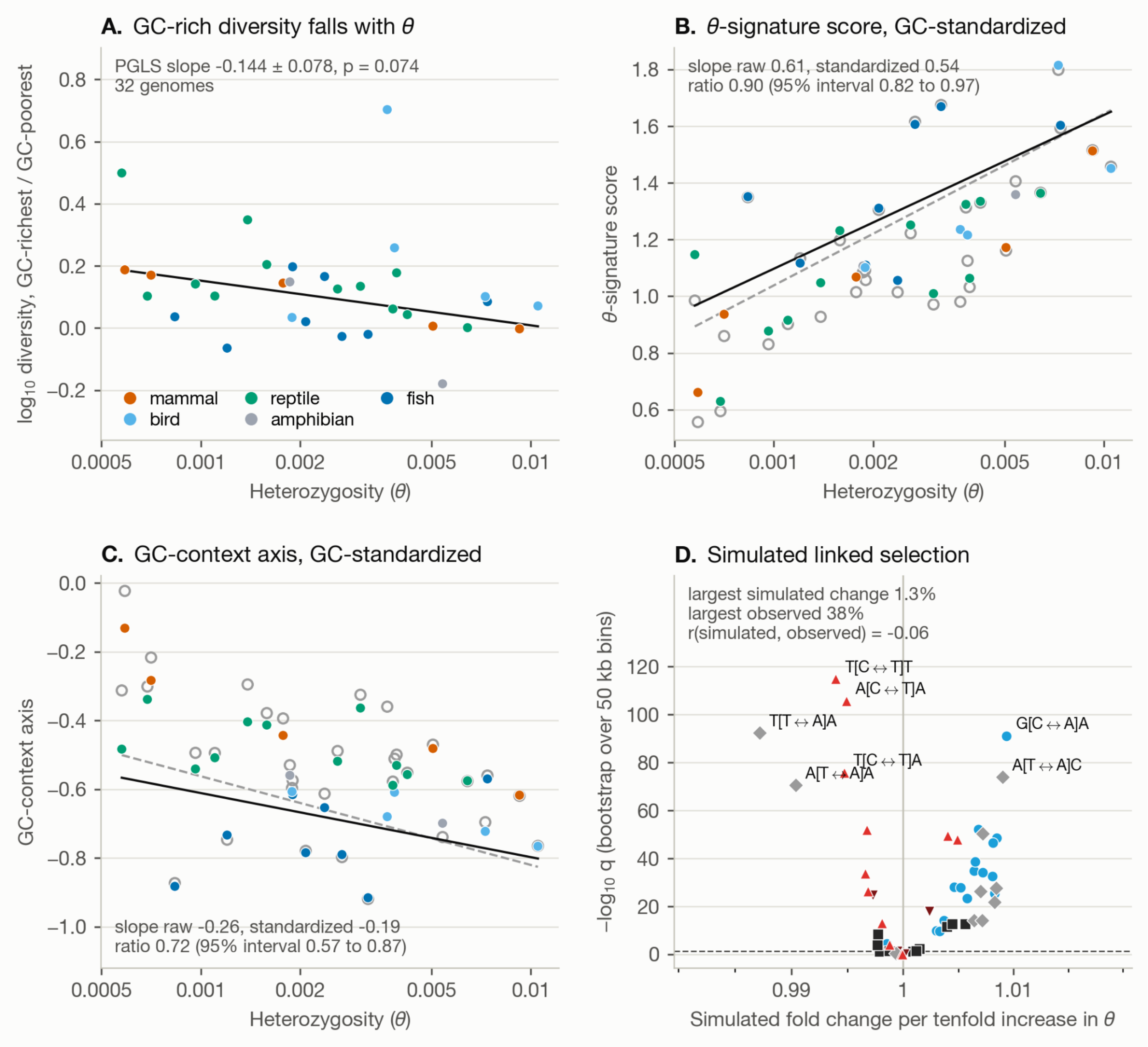


**Supplementary Figure 1: The response of the mutation spectrum to theta is not caused by linked selection on GC-rich, early-replicating DNA. A.** Diversity in the GC-richest fifth of 100 kb windows, relative to the GC-poorest fifth, falls with genome-wide heterozygosity in 34 vertebrate genomes. The line and slope are from PGLS (slope $-0.144 \pm 0.078$, $p = 0.074$, $32$ genomes). This plot shows that linked selection does remove diversity more strongly from GC-rich windows, as expected, but it is agnostic with respect to whether this moves the mutation spectrum with theta. **B.** Each species’ theta-signature score (its 52-class CLR spectrum projected onto the panel-wide theta loadings), computed from raw heterozygosity (hollow grey) and after GC-decile standardization (filled, colored by group), where SNVs are removed from GC-poor windows to remove the gradient shown in **B.** GC-decile standardization does not remove the theta signature. **C.** As in **B**, for the GC-content axis of the signature: the mean CLR of classes with two G/C flanking bases minus the mean of classes with two A/T flanking bases, within C<>A, C<>G, and C<>T classes. Standardization weakens this axis more than the full signature but does not remove it. **D.** Simulated response of the 52-class folded spectrum to theta, assuming that selection removes neutral diversity more strongly from early-replicating DNA in large-Ne species and that this is the only way Ne changes the mutation spectrum. Heterozygosity-weighted human SNV spectra from HPRC were computed separately for the early, middle, and late replicating thirds of the genome, annotated using GM12878 replication timing in 50 kb bins. Counts from each bin were re-normalized to remove triplet composition differences between bins (equivalent to humanizing other species’ spectra). These replication timing spectra were then mixed together in proportion to diversity, with the early third’s weight reduced $10^0$.144-fold per tenfold increase in theta. This is the vertebrate shift in GC-rich relative to GC-poor diversity measured in panel A of this figure. The x axis shows the magnitude fold-changes of the mutation spectrum shifts predicted under the linked selection model, per tenfold increase in theta. The y axis is the Benjamini-Hochberg *q* value from a block bootstrap over 50 kb bins; filled symbols have $q<0.05$. The largest simulated change is 1.3% per tenfold increase of theta, compared with up to 38% observed, and the simulated class pattern is uncorrelated with the observed one (r=-0.06).

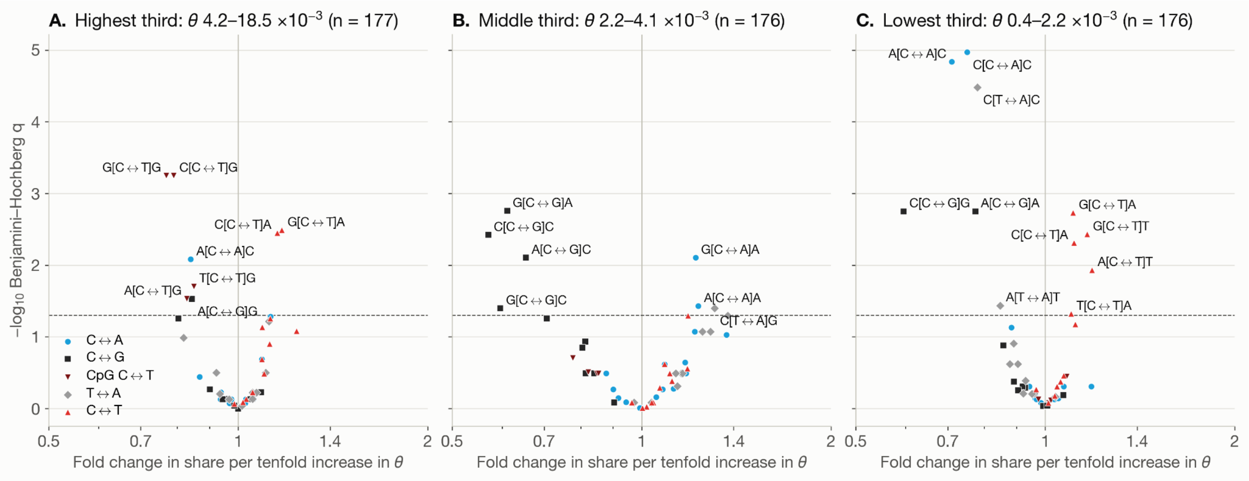


**Supplementary Figure 2: Dependence of the mutation spectrum on theta is qualitatively similar across high, medium, and low-diversity species. A.** Replication of Figure 2D restricted to the third of species with the highest heterozygosity. The main patterns from Figure 2D largely reproduce, including increased non-CpG C↔T with higher diversity and decreased C↔G, C↔A with higher diversity. **B.** Replication of Figure 2D restricted to the third of species with intermediate diversity. **C.** Replication of Figure 2D restricted to the third of species with the lowest diversity. Although this set of species likely have the highest error contamination, the global trends still reproduce.

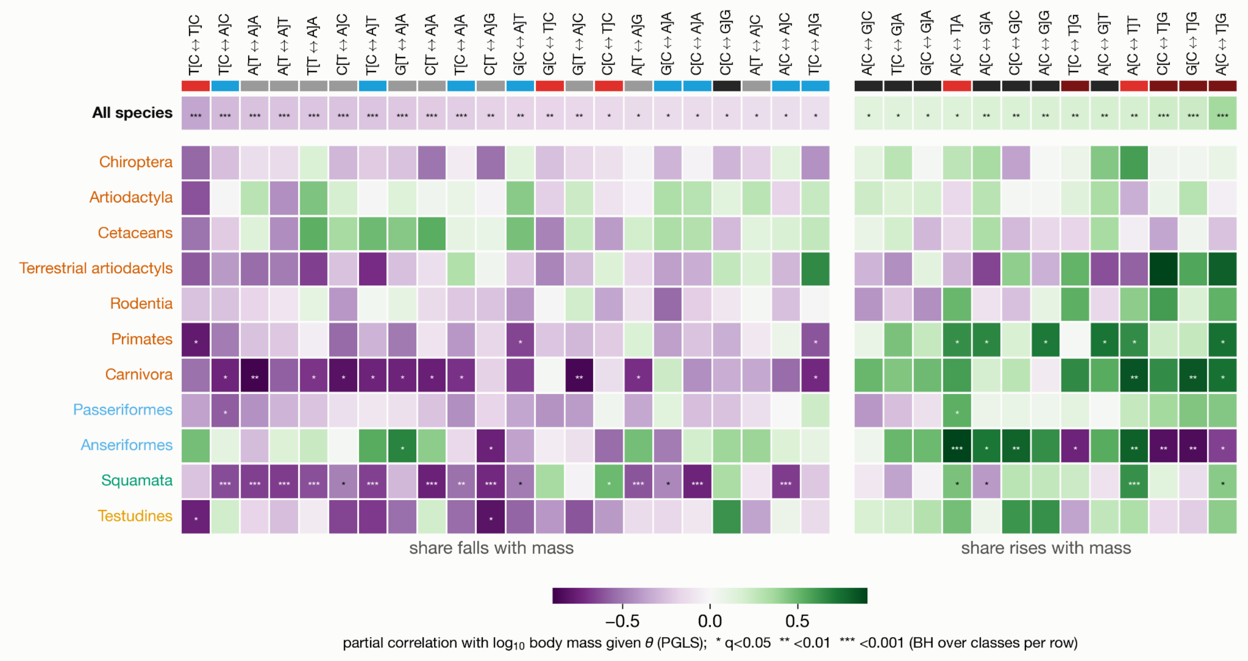


**Supplementary Figure 3: Cetaceans do not show the body mass trend seen in other clades.** PGLS correlations between the 52 folded triplet mutation channels and body mass. Order artiodactyla is split into cetaceans and terrestrial artiodactyla to show the differences between these suborders. No individual class association is significant within either sub-order, but cetaceans reverse the global trend in 24/35 mutation classes and terrestrial artiodactyls reverse 13/35 mutation classes.

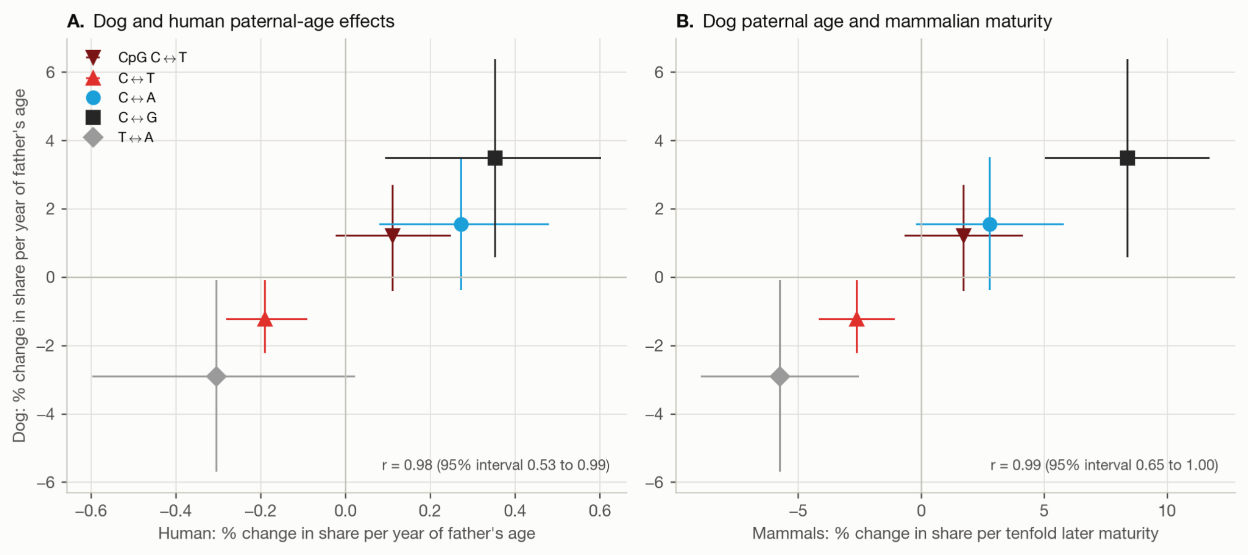


**Supplementary Figure 4: Dependence of the canine 1-mer de novo mutation spectrum on parental age tracks the human parental age signature and the mammalian maturity signature. A.** Percent change in the share of each 1-mer+CpG mutation type per year of paternal age is correlated between canines and humans. The effect size per year is ten times higher in canines, consistent with their shorter reproductive lifespans. **B.** Correlation between the response of the canine de novo mutation spectrum to paternal age and the response of the mammalian heterozygosity-based mutation spectrum to the age of reproductive maturity.

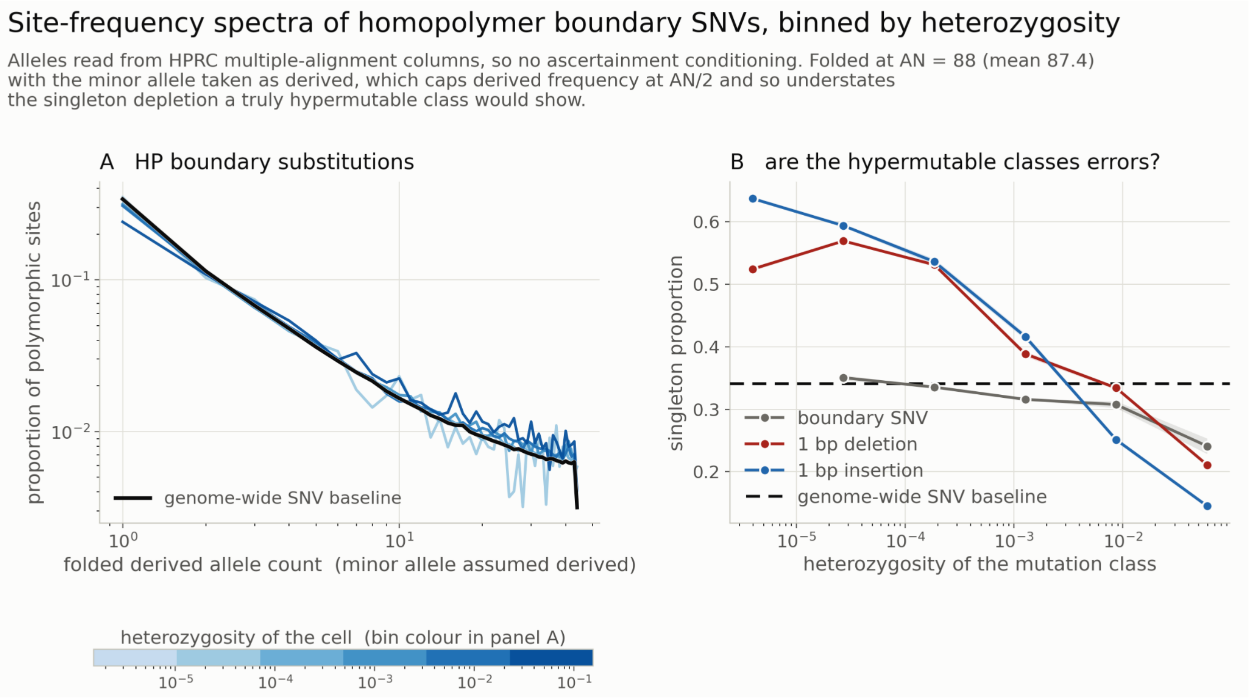


**Supplementary Figure 5: Site frequency spectra of boundary SNVs and homopolymer indels show evidence of authentic hypermutability. A.** Using HPRC variation, homopolymer boundaries were binned into log-spaced bins of mutability, with longer motifs generally more mutable than short motifs as seen in Figure 4A. For comparison, we computed the site frequency spectrum of all HPRC SNVs (black line). All mutation rate bins have site frequency spectra similar to the baseline black spectrum. The proportion of rare variants decreases as mutability increases, consistent with an increase in the proportion of mutations that occur at the same sites as other mutations. **B.** For comparison, insertions and deletions in the HPRC homopolymer tracts are enriched for singletons in low mutation rate bins, indicating that many of these variant calls are errors. In contrast, no boundary SNV mutation rate bin is enriched for singletons, indicating that these variants are no more likely to be errors than other SNVs. For both boundary SNVs and indels, the rates of authentic mutations appear to increase with motif length faster than error rates do, causing the proportion of singletons and rare variants to decrease.

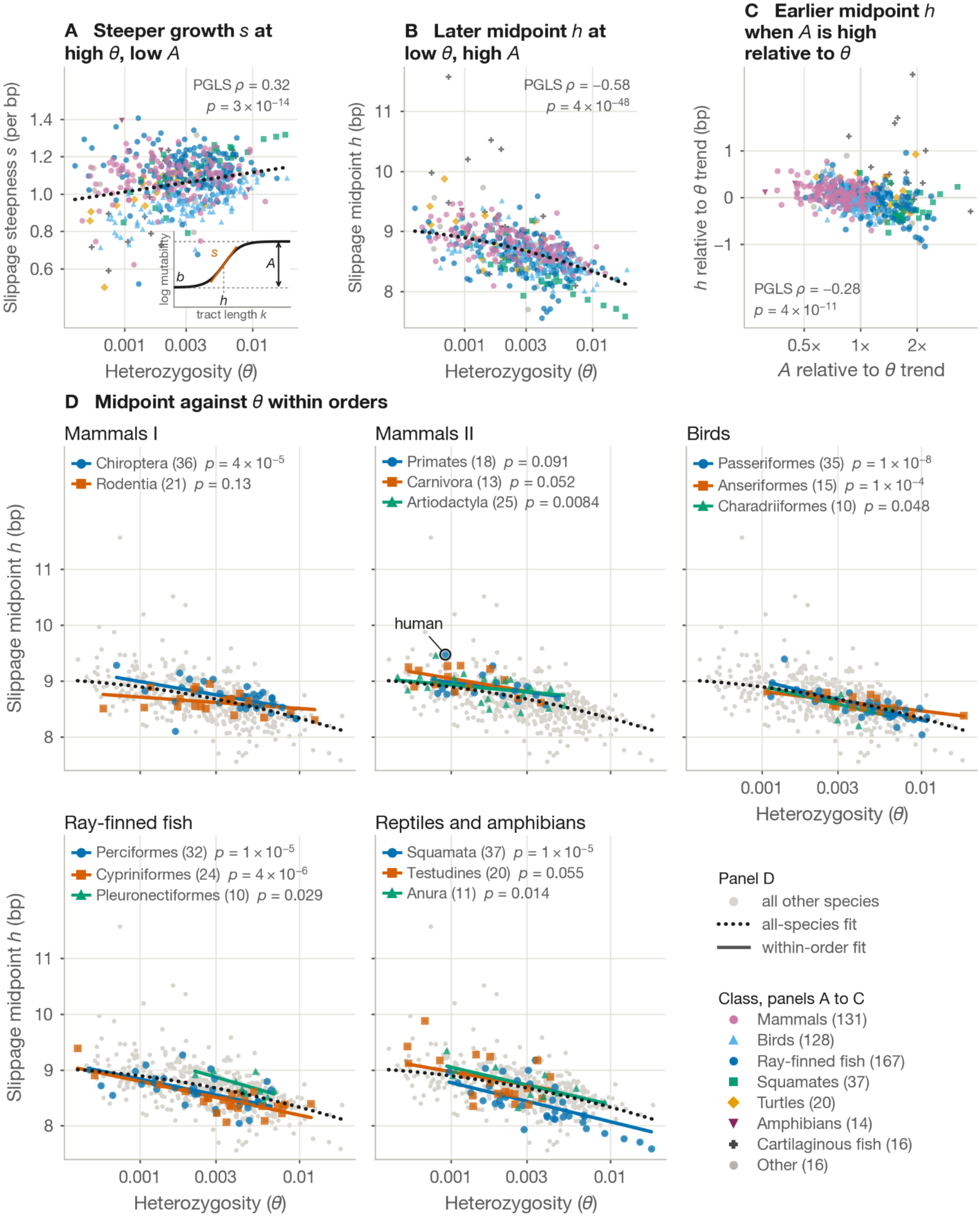


**Supplementary Figure 6: The slippage curve rises earlier and more steeply in species with high heterozygosity.** Each species' slippage curve is a logistic in tract length $k$ with baseline $b$, amplitude $A$, steepness $s$, and midpoint $h$ (**A** inset). Points in **A** to **C** are the 529 panel species, colored by class. **A.** Steepness $s$ against heterozygosity $\theta$. The curve rises more steeply in high-$\theta$ species, which are also the species with low amplitude $A$ (PGLS slope $+0.10 \pm 0.01$ per bp per tenfold increase in $\theta$, $r = 0.32$,

$p = 3 \times 10^{-14}$). **B.** Midpoint *h* against θ. The midpoint falls by 0.52 ± 0.03 bp per tenfold increase in θ (r = −0.58, $p = 4 \times 10^{-48}$), so low-θ species, which have the highest amplitudes, reach half of their rise at longer tracts. **C.** Amplitude *A* and midpoint *h* after removing their trends with θ. Among species with the same θ, those with higher amplitude have earlier midpoints (PGLS coefficient of *A* in a model of *h* on θ, $θ^2$ and *A*: −0.57 ± 0.08 bp per tenfold increase in amplitude, r = −0.28, $p = 4 \times 10^{-11}$). **D**. Midpoint against θ within the 14 orders with 10 or more species, with a PGLS fit for each order (solid lines; species counts in parentheses) and the all-species fit from **B** (dotted). The slope is negative in all 14 orders and significant at $p < 0.05$ in 10. Together, **A** and **B** imply that the whole rise, and not only its midpoint, shifts to shorter tracts as θ increases: the tract length at which a species' curve reaches 90% of its plateau, $h + \ln(9)/s$, has a median of 10.7 bp and falls by 0.76 ± 0.04 bp per tenfold increase in θ ($p = 7 \times 10^{-54}$). Low-θ species therefore climb further and keep climbing to longer tracts before leveling off. The pattern in C extends to the plateau in the same way: at a given θ, species with higher amplitude reach 90% of their plateau 0.43 ± 0.12 bp earlier per tenfold increase in amplitude ($p = 4 \times 10^{-4}$), so the between-species relationship at fixed θ runs opposite to the relationship generated by θ itself.

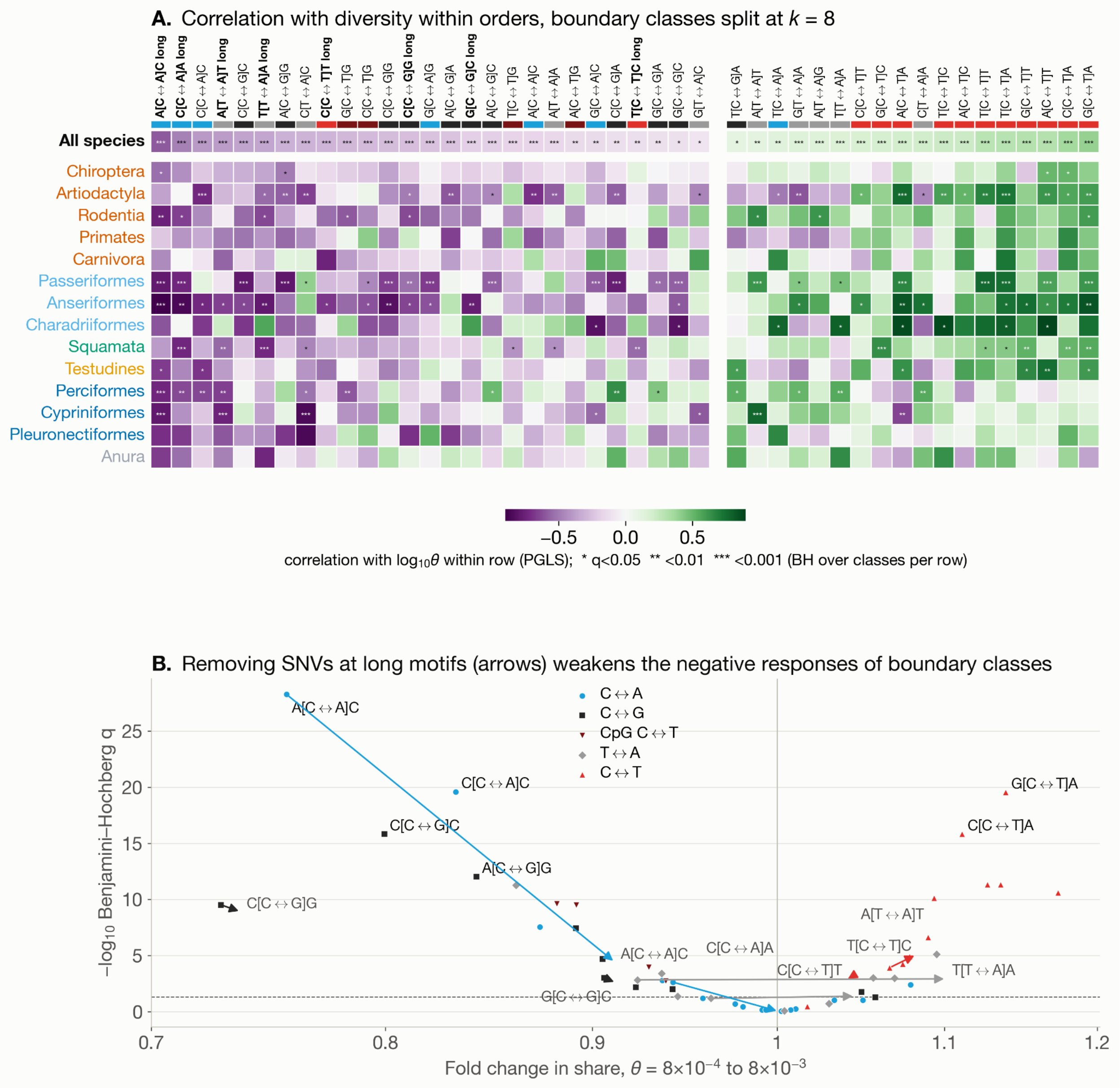


**Supplementary Figure 7: Dependence of boundary SNV frequencies and triplet SNV frequencies on heterozygosity. A.** PGLS associations of individual mutation types with diversity within individual orders. Boundary SNV classes XYY↔XXY are partitioned into long boundary SNVs (motif length $k \geq 8$), which are hypermutable due to slippage, and other XYY↔XXY mutations occurring outside these long motifs. 5 of the top 9 negative associations are long boundary SNV classes. The only transition classes that are negatively associated with $\theta$ occur at long homopolymer boundaries and within CpG contexts. **B.** Overall fold changes in the frequencies of individual mutation types with $\theta$. Arrows show the movement of XYY↔XXY mutation classes toward less negative $\theta$ associations after exclusion of SNVs occurring within homopolymer motifs of length at least 8.

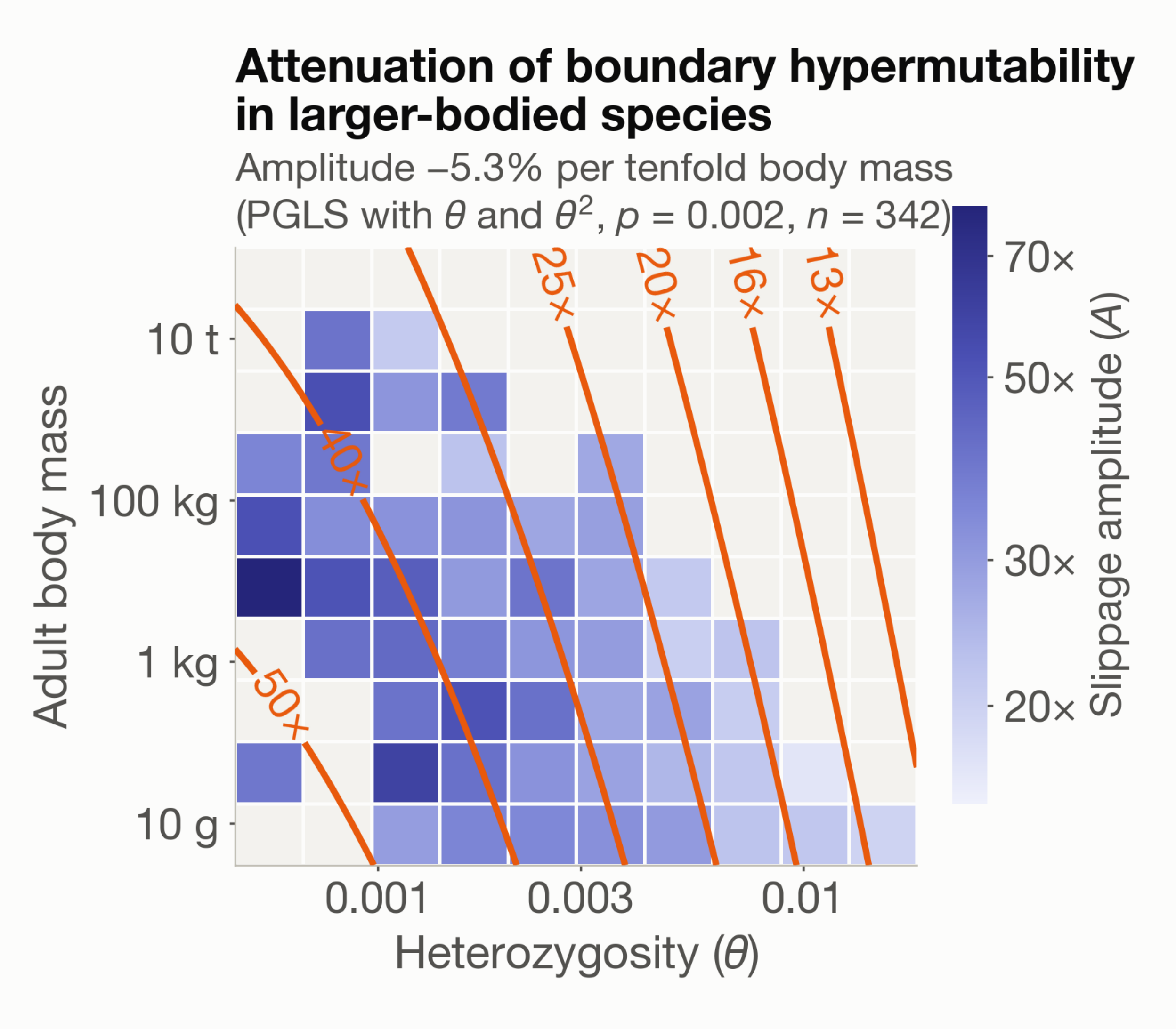


**Supplementary Figure 8: Joint dependence of boundary SNV amplitude on $\theta$ and mass.** Slippage amplitude as a joint function of $\theta$ and adult body mass for the 342 species with mass data. Each cell is colored by the mean amplitude of the species within it. Red lines are contours predicted to have the same amplitude by the PGLS model with $\theta$ and body mass as predictors; they tilt away from vertical because larger-bodied species have lower amplitude at a given $\theta$.

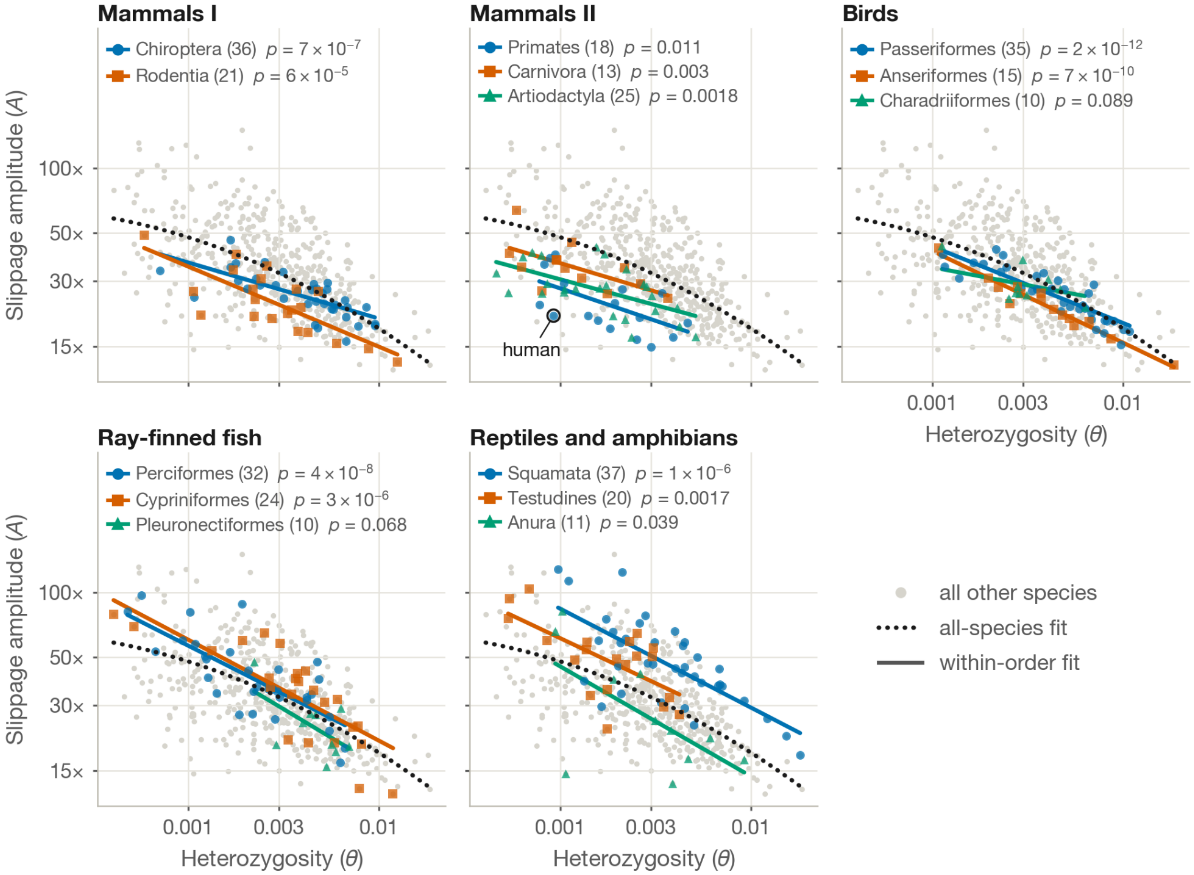


**Supplementary Figure 9: Slippage amplitude declines with genetic diversity within individual vertebrate orders.** Each panel repeats the relationship between slippage amplitude (A) and genome-wide heterozygosity (θ) from Figure 4C and highlights two or three orders. Grey points are all other species in the panel, and the dotted curve is the quadratic fit to all species, identical in every panel. Colored points are the species of the highlighted orders, and each solid line is the phylogenetic least-squares fit of A on θ within that order, drawn across the order's range of θ. Numbers in parentheses are species per order. The human genome is circled and labeled in the second panel. Orders are grouped by taxonomic class for display only; fits are made separately for each order. Slopes, standard errors and p values are given in Table S9.

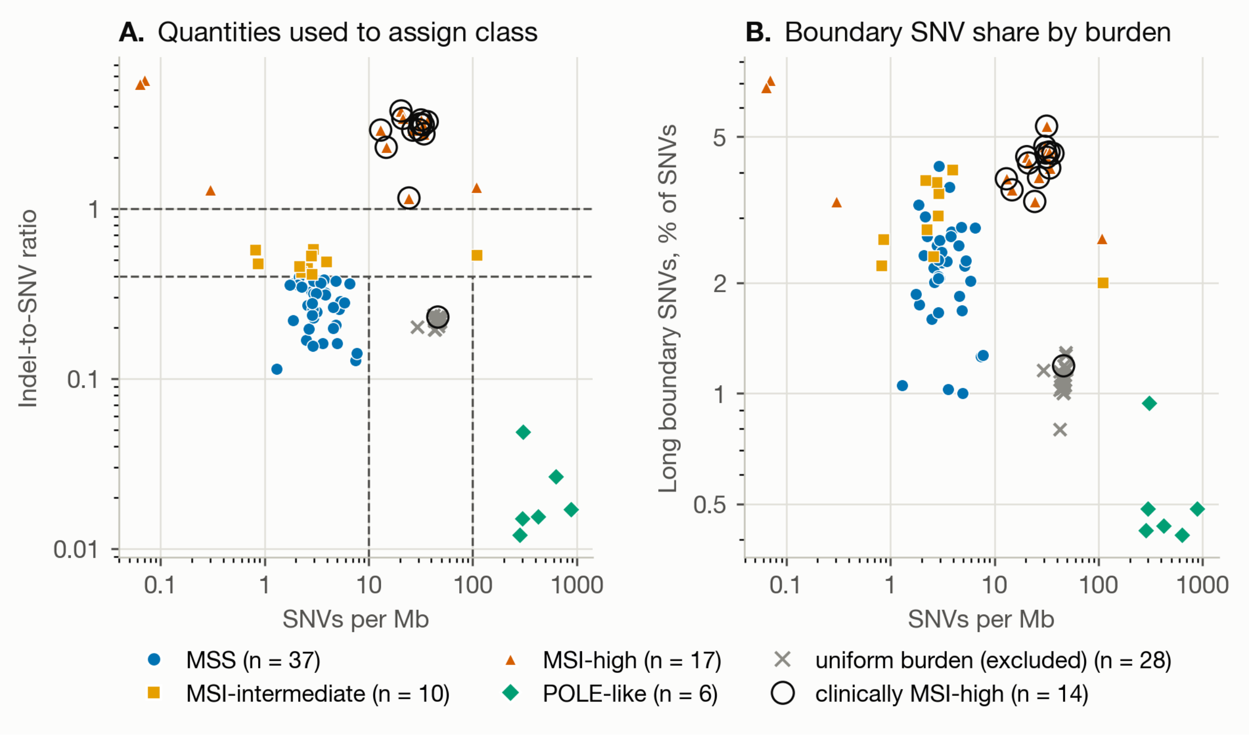


**Supplementary Figure 10:** Classification of colorectal tumors by repair status. **A**. Indel-to-SNV ratio and SNV burden for 98 colorectal tumors (Kim et al. 2026). Dashed lines mark the thresholds used to assign classes: tumors with ratios of at least 1.0 were classed MSI-high and those between 0.4 and 1.0 MSI-intermediate; below 0.4, tumors with at least 100 SNVs per Mb were classed POLE-like, and those with 10–100 SNVs per Mb formed a uniform-burden group that was excluded. **B**. Long boundary SNVs ($k \geq 8$) as a percentage of all SNVs, plotted against SNV burden. The 28 excluded tumors have nearly identical burdens (29–49 SNVs per Mb) and boundary SNV shares ($1.09 \pm 0.09\%$), which suggests a technical rather than biological origin. Ringed points are tumors called MSI-high clinically by PCR or immunohistochemistry.
